# Spectre: A rapid copy number caller for long reads

**DOI:** 10.64898/2026.12.18.775254

**Authors:** Philippe Sanio, Claudia M.B. Carvalho, Luis F. Paulin, Fritz J. Sedlazeck

## Abstract

Large copy-number variants (CNVs) remain challenging to detect from long-read sequencing as coverage-based methods operate on fewer independent molecules than comparable short-read data. We present Spectre, a fast CNV caller for long-read sequencing data that combines normalized coverage with optional allele-frequency and breakpoint evidence. Spectre recovered all CNVs supported by sequencing in the Coriell benchmarks and 21 of 24 complex *MECP2*-associated CNVs, including terminal events. Population mode enables inheritance and cohort-level analysis, and application to 1,019 ONT genomes demonstrated scalability to population datasets within minutes per sample. Spectre provides a lightweight framework for large-CNV discovery and interpretation.

## Background

Over the past two decades, genomic medicine has transformed our understanding of human diseases by revealing that a vast array of conditions are linked to underlying genetic components ^1^. These range from complex disorders, such as cardiovascular diseases (CVD) ^2,3^, and cancer ^2,4^, to Mendelian disorders ^5,6^ such as *MECP2*-related conditions like *MECP2-*duplication syndrome (MRXSL; MIM: 300260) and Rett syndrome (RTT; MIM: 312750) ^7,8^.

Large copy-number variants (CNVs), including deletions and duplications, contribute to numerous genetic diseases by altering gene dosage. These changes can be detected through deviations in sequencing coverage across affected genomic regions ^9,10^. CNVs can range from kilobases to several megabases in size, including alterations affecting entire chromosome arms or whole chromosomes ^11^. Historically, extensive studies using short-read sequencing (SRS) have highlighted the prevalence and impact of CNVs in the human population and established their role in human health^12,13^. There are now many cases reported where CNVs directly modulate the severity of conditions such as cardiovascular disease (CVD) and MRXSL ^14^, and can drive cancer progression through oncogene overexpression or the loss of tumor suppressors ^8,15–17^.

Despite their established clinical relevance, accurate detection and characterization of CNVs remain challenging, even with established short-read sequencing (SRS) methods. CNV breakpoints frequently occur within repetitive regions, contributing to CNV formation in the first place ^18^. However, ambiguous short-read alignments within these regions complicate breakpoint resolution and the interpretation of clinically relevant CNVs, as exemplified by rearrangements involving *MECP2* ^8,10,19^. Furthermore, multiple library and sequencing biases impact SRS-based CNV calling and change over time (e.g., PCR bias, GC bias), making it hard to choose parameters or filters appropriately for the correct sequencing version^20^. These downsides are where long-read sequencing (LRS) technologies offer potential improvements in CNV calling. Despite these advantages, comparatively few CNV callers have been specifically developed for long-read sequencing data.

Recent improvements in LRS platforms such as Oxford Nanopore Technologies (ONT) and Pacific Biosciences (PacBio) are now enabling population-scale sequencing and the simultaneous characterization of multiple classes of genetic variation^21^. By producing continuous reads spanning tens of kilobases (kbp) to several megabases (Mbp) ^22,23^, LRS can traverse complex repetitive regions to resolve long genomic variants ^24,25^. This is particularly important when assessing paralogous genes or genes in repetitive genomic regions that are often medically important (e.g., *LPA, NOTCH2NL*, etc.). Previous studies have shown that LRS enables more comprehensive characterization of over 380 genes that are difficult to resolve using SRS ^26^ . While LRS technologies offer significant advantages over short-read (SR) platforms, particularly in identifying complex genomic regions, accurate CNV calling remains a challenge ^21^. Coverage-based CNV callers typically estimate local copy number from read counts or sequencing depth within genomic windows. At comparable sequencing depths, long-read datasets contain fewer independent DNA fragments across sufficiently large genomic intervals than short-read datasets, increasing the spatial correlation of coverage measurements and potentially reducing the statistical power to detect copy-number changes. These differences limit the direct transfer of coverage-based methods and statistical models developed for short-read sequencing to long-read datasets. Although long-read SV callers have substantially improved breakpoint-resolved variant discovery, they remain limited in their ability to detect large copy-number alterations. This is due to multiple factors, such as alignment challenges, as SV callers interpret read breaks and their CIGAR events. For larger CNVs, aligners such as minimap2^27^ struggle to accurately split the reads to represent the often more complex events underlying CNVs. Chromosome-arm-scale CNVs present an additional challenge because their breakpoints frequently occur within centromeric or pericentromeric regions, where repetitive sequences can lead to ambiguous read alignments. Thus, SV callers still struggle to characterize large CNVs overall^28^.

Here, we introduce Spectre, an open-source CNV caller designed specifically for long-read sequencing data independent of the underlying sequencing platform. Spectre focuses on large copy-number alterations, complementing existing breakpoint-based SV callers. To ensure fast and easy execution, Spectre leverages coverage files from tools like Mosdepth^29^ and processes them within seconds, enabling large-scale applications (e.g., population). By using coverage as the primary signal, Spectre can call CNVs as small as 25 kbp in as little as one minute, while keeping the true positive rate high and the false positive rate low. To address the challenge of fewer independent reads, Spectre uses b-allele frequencies from SNVs and can also incorporate SV breakpoint information to better harmonize CNV and SV calls. In addition to single-sample calling, Spectre provides a comparison/population mode that consolidates CNV calls across multiple samples, facilitating inheritance analysis, candidate de novo CNV identification, and population-scale studies. This enables applications for inheritance, somatic, or de novo CNVs. Furthermore, Spectre provides a per-chromosome visualization, enabling an intuitive assessment of CNV candidates for non-expert users.

## Results

### Spectre integrates coverage, allele-frequency, and breakpoint evidence for long-read CNV calling

Spectre operates on sequencing coverage profiles and optional SNV calls, enabling its application to data generated by different long-read sequencing platforms. Spectre consists of two major stages: candidate discovery **(Figure 1A)** and CNV refinement and filtering **(Figure 1A and Figure 1B**; see Methods for details). First, as shown in **Figure 1A**, Spectre identifies candidate CNVs using normalized genome-wide coverage profiles over a specified window of 1 kbp bins by default ^29^. Candidate thresholds are automatically calibrated per dataset either directly from the coverage distribution **(Figure 1A)** or, when available, from b-allelic frequencies of heterozygous SNVs. Spectre masks unresolved and difficult-to-map genomic regions using configurable blacklist regions (see methods) to avoid common artifacts in CNV calling.

**Figure 1:**
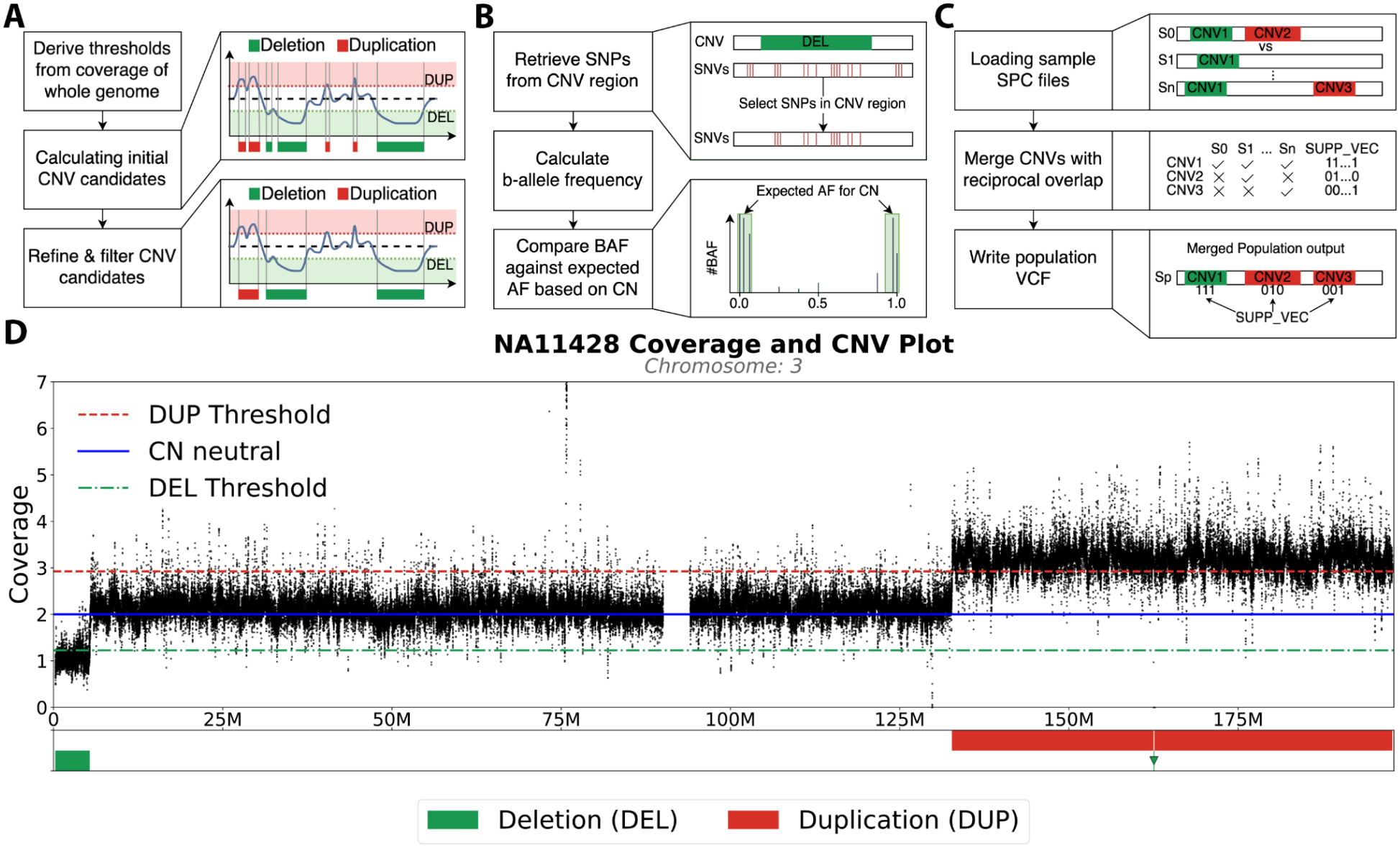
Overview of Spectre. **A)** Highlights the two major stages of Spectre (details in the method section). First, we derive thresholds from the coverage data. Second, initial CNVs are generated. Third, we merge and filter the initial CNVs. **B)** Shows the steps for CNV filtering based on b-allele frequency (BAF) from the SNVs used in the region of the CNV to determine if they are in concordance with the expected copy number of a CNV based on the BAF. **C)** Shows the population mode, where other samples that have run through Spectre before (SPC files) can be used to search for supporting CNVs with the same CNV type (DEL/DUP), copy number, and within a reciprocal overlap range. Finally, it outputs a population VCF. **D)** Showcases our coverage plot visualization of CNVs on a per-chromosome level to assess CNVs in a Coriell sample that contains a large DEL on 3p and two DUPs flanking a small DEL on the long 3q arm. The scatter plot in the upper part of the coverage plot shows ploidy-normalized coverage, with the deletion (green dashed line) and duplication (red dash-dotted line) thresholds and the copy-number-neutral line (blue solid line) for each chromosome, accounting for the specific ploidy state. The second plot in the lower panel shows the CNV position, with bars at the DEL (green) and DUP (red) locations. For CNVs smaller than 1 Mbp, we add a triangle in the same color as the CNV bar.

Second, we refine candidate CNVs by merging adjacent CNV segments into contiguous events followed by applying filters based on event size, copy-number confidence, local genomic landscape, and coverage noise **(Figure 1A)**. When SNVs are provided, Spectre evaluates whether the observed b-allele frequencies (BAFs) are consistent with the inferred copy-number state (**Figure 1B**). Spectre can additionally annotate CNVs with supporting breakpoint evidence from SV callers such as Sniffles ^8^. Each final CNV is assigned a Phred-like quality score based on its normalized coverage deviation and is reported in standard VCF and BED formats, along with chromosome-wide coverage visualizations.

Furthermore, Spectre supports population-scale CNV analysis by storing intermediate results in a compressed JSON-like format (SPC, **Figure 1C)**. During joint analysis, Spectre matches CNVs across samples using reciprocal overlap (80% by default), enabling rapid identification of shared and private events. The resulting population annotations report supporting samples, sample-specific CNV characteristics, and support vectors, facilitating downstream cohort analyses and large-scale CNV catalog generation.

Spectre also provides an automatic visualization for reviewing individual CNVs **(Figure 1D)**. For each chromosome, Spectre creates a coverage plot consisting of ploidy-normalized coverage and the corresponding CNV candidates. These plots enable quick, easy assessment of the called CNVs.

### Spectre recovers known large CNVs with fewer unmatched calls

We benchmarked Spectre using three commercial cell lines with known CNVs (NA11428, NA13590, and NA21886) ^30^ sequenced with the Oxford Nanopore R10 kit, and compared it to well-established CNV callers, HifiCNV ^31^ and CNVPytor ^32^, and an SV caller, Sniffles^8^. These cell lines have eight known large deletion (DEL 112 kbp to 25.4 Mbp) and duplication (DUP 102 kbp to 35.3 Mbp) events affecting the phenotypes of the individuals ^30^. A detailed variant description is provided in **Supplementary Table 1**. Overall, Spectre detected seven of eight CNVs across all samples (**Figure 2A**), requiring one to three minutes per sample. **Supplementary Table 2;** see methods. For NA11428, Spectre detected all four CNVs (2 DELs and 2 DUPs) on chr3, which include a known 112Kbp DEL between the two large DUPs (29.8 and 35.3 Mbp, respectively; **Figure 1D)**. Additionally, Spectre reported a 52 kbp DEL, which upon further inspection was cataloged as a false positive (FP). In comparison, HiFiCNV also detected all four CNVs and ten FP CNVs. Next, CNVPytor called three out of four CNVs with two FPs. Finally, Sniffles called one out of four CNVs and produced nine FP calls.

**Figure 2:**
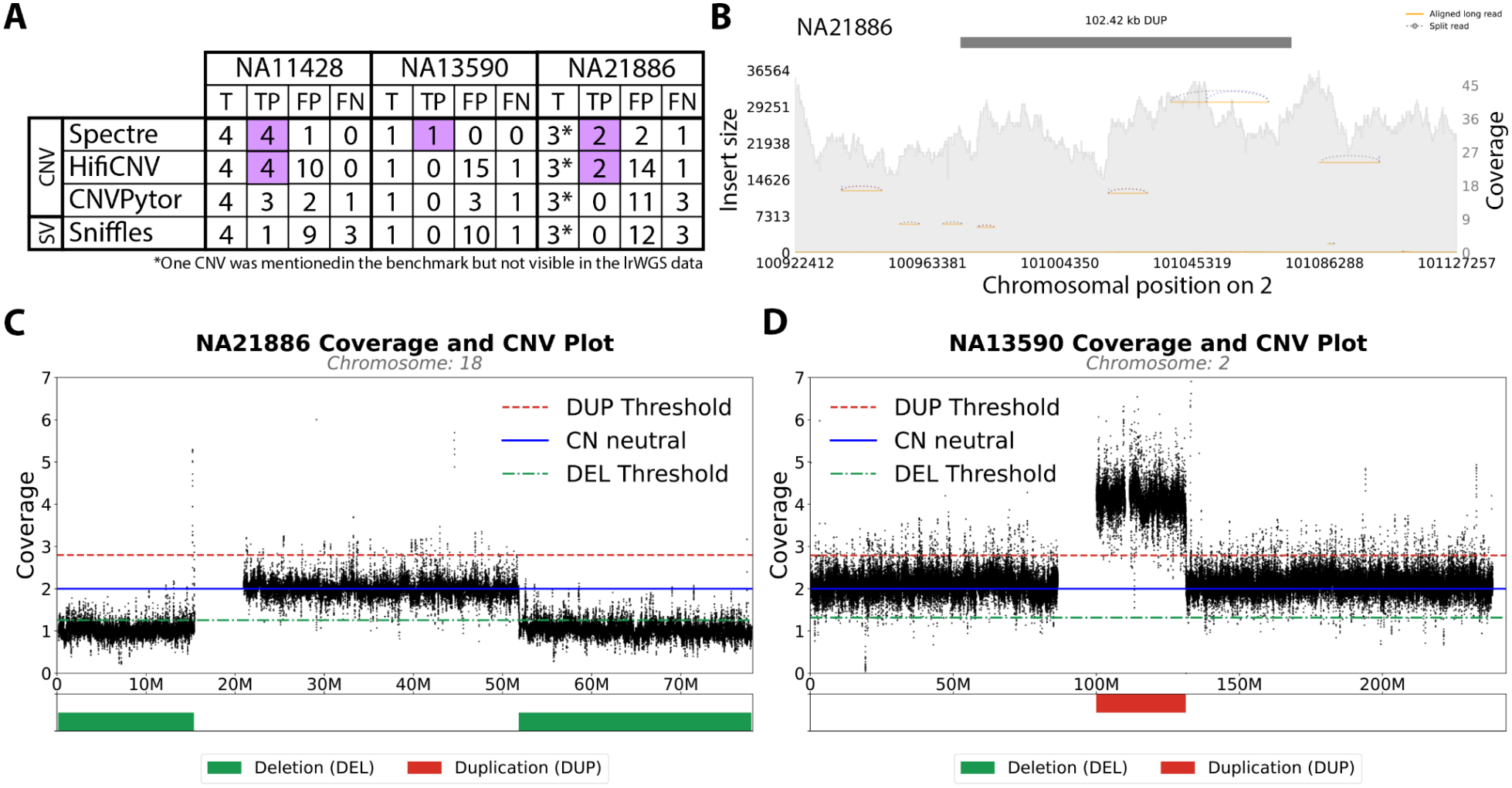
CNV calling performance on Coriell samples. **A)** Variant calling performance of Spectre, CNVPytor, HifiCNV, and Sniffles across the three Coriell benchmark datasets with a total of eight CNVs. (T=possible variants, TP=true positive, FP=false positive, FN=false negative). Of the eight possible CNVs, one was missing from the dataset. Fields highlighted in purple: all available CNVs have been called by the individual variant caller. **B)** Shows a coverage plot from samplot, which indicates no abnormality in the coverage data, thus suggesting no variant is present in this location. **C)** Visualization of chromosome 18 with two large DELs in the Coriell sample NA21886. **D)** Visualization of chromosome two and the DUP in the Coriell sample NA13590.

For sample NA21886, previous reports show a 102kbp DUP in chr2 and two DELs of 15 Mbp and 25 Mbp on chr18. First, no tool detected the 102kbp DUP, and manual curation with Samplot ^33^ revealed no apparent coverage change at the reported CNV interval (**Figure 2B**), suggesting this CNV was absent from the sequenced sample. Next, **Figure 2C** shows the two large DELs detected by Spectre. Additionally, we called two DELs (in chr4 and chr14, respectively), both of which had a low number of SNVs, and thus could not be tested for BAF consistency **(Supplementary Table 2)**. HiFiCNV called two of the two CNVs with 14 FPs. CNVPytor missed the two CNVs and called 11 FPs. Sniffles missed the two CNVs and called only 12 FPs in this sample. Next, sample NA13590 contained a single 33 Mbp DUP on chr2 near the centromere. Spectre successfully called the DUP (shown in **Figure 2D** as a red bar), with no FPs. HiFiCNV missed this CNV while calling 15 FPs. CNVPytor missed the CNV and called three FPs. Sniffles missed the CNV and called 10 FPs. Comparing overall FP rates, Spectre called 3 FPs, HiFiCNV identified 39 FPs, and CNVPytor called 16. Sniffles reported 31 FP SVs across the three samples (∼10.3 per sample). To assess the contribution of SNV and SV information to CNV calling, we evaluated Spectre across four configurations (Supplementary Table 2). Coverage alone was sufficient to recover all seven previously reported CNVs supported by the sequencing data. Incorporating SNV information flagged all three additional CNV calls and one previously characterized deletion as having insufficient SNV information for BAF assessment. Furthermore, incorporating SV information provided breakpoint support at one or both boundaries of all seven recovered CNVs (**Supplementary Table 1**).

To assess the impact of sequencing depth on CNV calling, we downsampled the three Coriell genomes to coverages ranging from 5x to 30x (**Supplementary Table 5**). At 5x coverage, Spectre reported a substantially increased number of CNVs (139 across the three samples), of which 87% were smaller than 100 kbp. In contrast, the number of reported CNVs remained relatively stable at sequencing depths of 10x and above (9-12 CNVs across the three samples). These results highlight the increased susceptibility of smaller CNV calls to increased coverage-related noise at low sequencing depths.

### Spectre resolves complex and terminal CNVs in rare disease genomes

Next, we analyzed 27 ONT samples, which include six complete trios and nine proband-only samples with matching SNVs called with Clair3 ^34^. These samples are part of a rare disease collection of CNVs affecting the *MECP2* gene that can lead to neurodevelopmental disorders^7,14^. *MECP2* is a dosage-sensitive gene, with deletions, duplications, and higher-order copy-number alterations contributing to distinct neurodevelopmental disorders ^14^. Segmental duplications surrounding *MECP2* facilitate recurrent and complex genomic rearrangements, complicating the accurate characterization of copy-number alterations at this locus ^8^. In previous work, these samples were characterized using multiple sequencing technologies and manual curation, highlighting the complexity of these *MECP2*-altering events and regions ^8^.

Overall, this cohort reported 24 CNVs, of which Spectre detected 21, with 18 located on chrX and three on chrY. **Supplementary Table 3** shows the reported complex structures across the cohort. We split this cohort into simple duplications (three events), terminal DEL/DUP (12 events), and complex events (11 events) First, for the simple duplication, in sample BH13948 (**Figure 3A)**, Spectre detected a duplication position at X:152,798,000-153,417,000, compared to a previous report at X:152,808,716–153,487,348, whereas HiFiCNV and CNVPytor did not report a CNV in this region. Next, in sample BH14233 **(Supplementary Figure 1)**, Spectre detected a duplication at X:153,071,000–153,418,000, overlapping the previously reported interval at X:153,084,841–153,414,342, while HiFiCNV and CNVPytor did not report it. Finally, for sample BH15642, no tool reported the 109 kbp DUP in chrX (**Supplementary Table 3**).

**Figure 3:**
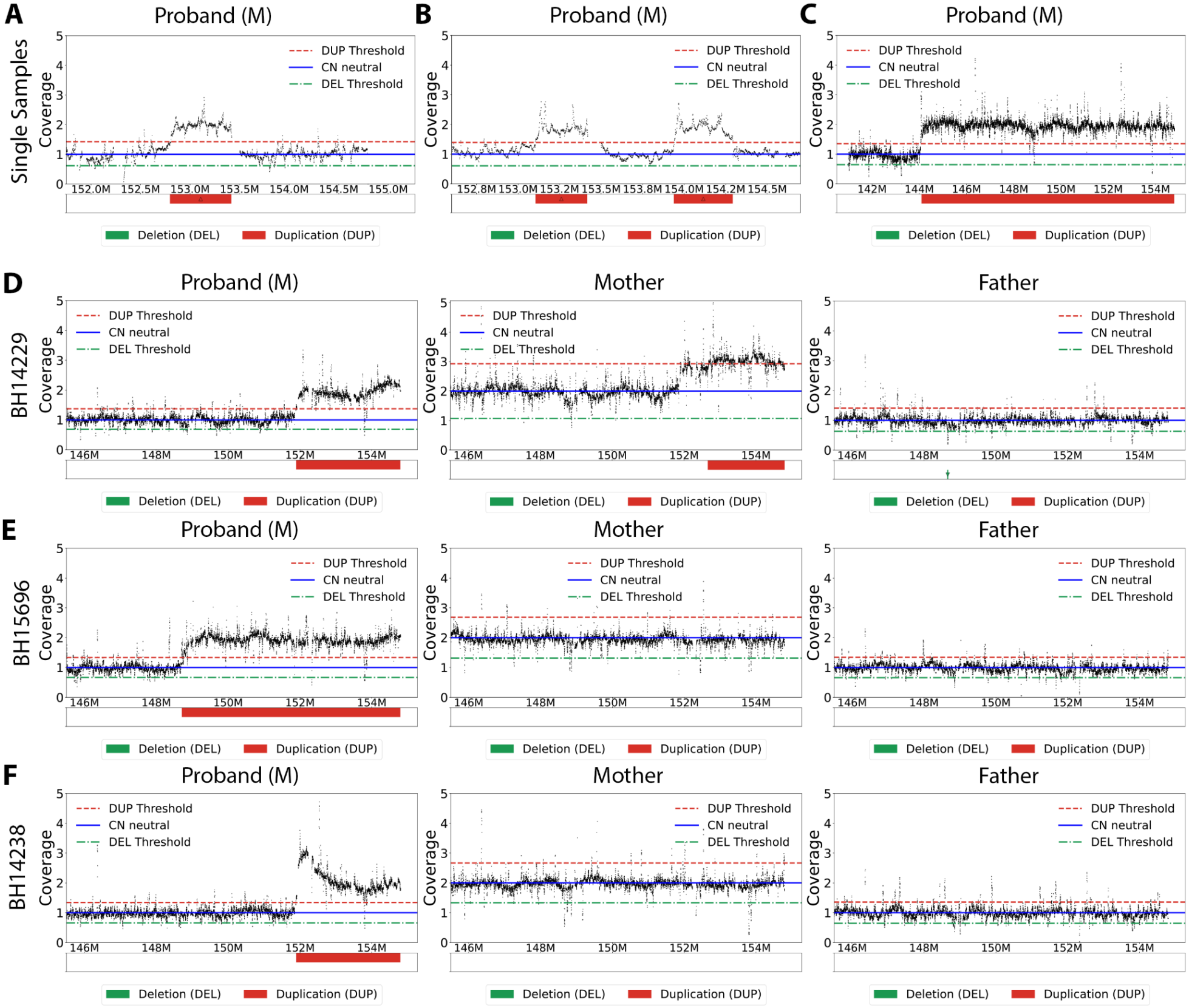
Visualizing known CNVs across MECP2 cases using the coverage plots described in Figure 1. **A)** Shows the coverage plot of the single sample BH13948, in which Spectre calls a 619 kbp copy number 2 (CN) DUP event at X:152,798,000-153,417,000 **B)** Shows the coverage plot of the single sample BH13947 showing the two known CNVs at X:153,105,000-153,417,000 and X:153,938,000-154,293,000 **C)** Shows Spectre calling a DUP event in BH13949 across a possible DUP/TRP/DUP location at (X:144,092,000-154,796,000) but missed the first DUP event ( 8.5 kbp) in the right before it at X:144,057,799-144,066,387. **D)** To visualize the trio cases, three coverage plots are used to show the proband (left), mother (middle), and father (right). In the BH14229 trio, Spectre shows that the proband (male) has a DUP with CN2 and the mother a DUP with CN3, while the father has only copy-number-neutral coverage around CN1 on chrX. Both the proband and mother have an extra copy in the MECP2 region, which visually confirms the DUP is inherited from the maternal side. **E)** Shows the trio BH15696, which contains a known 32 kbp de novo DUP (32 kbp at X:148,351,664-148,384,182) which was missed by Spectre, and a 6.5 Mbp DUP (at X:148,706,667-155,270,560) which was called by Spectre as a 6.1 Mbp DUP. Comparing the plots, neither the mother nor the father shows evidence of two duplication events, as their coverage in this region falls within the expected copy-number-neutral range. **F)** Shows the trio BH14238 in which Spectre detected a de novo duplication at X:151,894,000-154,796,000, which no other tools have reported. Comparing the proband against the coverage plots of the mother and father supports the de novo DUP.

Next, we assessed terminal CNVs, which are challenging for breakpoint-based SV callers because rearrangements extending to chromosome ends may lack sufficient uniquely alignable sequence to reconstruct both variant boundaries ^8^. Sample BH15646 contains two terminal CNVs: a DEL in the p-arm of chrX and a DUP in the q-arm. Spectre detected the DUP as a terminal event; moreover, it identified the DEL (X:0-1,405,994) as a DUP at X:1,323,000-2,749,000. **Supplementary Figure 2** shows an increased coverage pattern, suggesting a duplication in the aforementioned region of chrX, moreover, pseudoautosomic regions PAR1 and PAR2 which are more similar to autosomes are challenging for CNV detection, and are prone to cause false calls in the X chromosome in males. HiFiCNV detected both the DUP and DEL, while CNVPytor failed to detect any event. Finally, sample BH15692 contains three CNVs: a DUP in the chrX q-arm and a complex event involving a DUP and DEL in the chrY q-arm. **Supplementary Figure 3A** shows that Spectre detects the DUP on chrX, **Supplementary Figure 3B** shows the DUP and the partially detected DEL on chrY which is a result of the unresolved regions in the reference. HifiCNV missed both DUP events but also partially called the chrY DEL. CNVPytor did not report any of these events. The remaining terminal events are described in **Supplementary Table 3**. Next, we assessed the performance of Spectre on eleven complex CNVs that are composed of a triplication (TRP) flanked by two DUPs (DUP-TRP/INV-DUP) and an inversion flanked by duplications (DUP-NML-INV/DUP). For sample BH13947, two reported DUPs from which Spectre detected both at X:153,105,000-153,417,000 and X:153,938,000-154,293,000, as shown in **Figure 3B**.

Interestingly, the previous report showed that Sniffles called two INV events at X:153,106,249-153,937,616 and X:153,492,860-154,294,604, thus depicting the complexity of these rearrangements. **Figure 3C** shows the results of sample BH13949, here Spectre was not able to detect the first DUP (X:144,057,799-144,066,387) and reported a single DUP event spanning the TRP and the second DUP (X:144,092,000-154,796,000). **Figure 3C** shows that the coverage pattern suggests only a DUP event. HifiCNV missed all three CNV events but called two DELs flanking the reported DUP in the q-arm of chrX. CNVPytor did not call any CNVs in this location. Next, for BH15700, Spectre highlighted the key CNV information (**Supplementary Figure 4**), which includes another known (DUP-TRP/INV-DUP). Spectre called a single DUP (X:153,152,000-153,610,000) event 20.6 kbp after the known start position of the first DUP (X:153,131,406-153,409,337), spanning over the TRP and second DUP and ending at 153,610,000. HiFiCNV and CNVPytor did not detect a CNV in this region, but Sniffles detected an INV event X:153,131,086-153,520,844 that starts within 320 bp of the first DUP and ends 2,326 bp before the TRP/INV starts. This is expected, because the TRP segment in this DUP-TRP/INV-DUP arrangement is inverted relative to the flanking duplication^35^, and consistent with prior long read evaluations at this region ^8^. Nevertheless, Sniffles did not report the duplication or triplication happening at the same region. Finally, sample BH15701 also shows a DUP-TRP/INV-DUP complex CNV. Here Spectre misses the initial start of the first DUP by 2.8 kbp but calls a DUP event across the (DUP-TRP/INV-DUP) complex at X:153,192,000-153,632,000 (**Supplementary Figure 5)**. HiFiCNV and CNVPytor missed this CNV complex.

Next, we utilized Spectre’s population mode to identify if any of the studied CNVs were maternally inherited or *de novo* mutations in the proband (see methods). Spectre correctly identified the origin of all CNVs called in the four trio datasets with available CNV inheritance information. Proband BH14229_1 contains a known 3.3Mbp terminal DUP that was inherited maternally. Spectre detected a 2.9 Mbp DUP in the proband and a CNV with CN3 in the mother **Figure 3D**. As expected, no CNV was found at the location of interest in the paternal sample when comparing the coverage plots of the trio **Figure 3D**. HiFiCNV called at X:152,978,000-155,270,000 and CNVPytor missed this causative DUP. Sniffles called an INV event 26 kbp after the known DUP until the end of chrX. For the next case, BH15642, Spectre created a CNV candidate but filtered out the DUP event (**Supplementary Figure 6)** because of low and noisy coverage signal. Neither HifiCNV nor CNVPytor called any DUP event in this region. Sniffles called a 97,342 bp long DUP at X:153,289,208-153,386,550. For the trio of BH15696, Spectre correctly called the known de novo DUP (X:148,706,667-155,270,560) as a 6.1 Mbp DUP, as shown in the coverage plots between the proband and his parents in **Figure 3E**. HiFiCNV called two DUP events separated by 1.65 Mbp overlapping by 1.26 Mbp with the known CNV, while CNVPytor missed this CNV. Spectre, HiFiCNV, and CNVPytor missed a small DUP on ChrX (32kbp). Only Sniffles called it a BND. On chrY Spectre only partially called the 35.4 Mbp (Y:24,008,000-59,373,566) DEL as a 4.8 Mbp DEL **(Supplementary Figure 7)**, as the blacklist mostly covered it. HiFiCNV called a 376 kbp DEL, and CNVPytor and Sniffles did not call any DELs in those regions.

Further, in sample BH14238 Spectre found a previously reported ^14^ 2.9 Mbp *de novo* DUP at X:151894000-154796000, which overlaps with the *MECP2* region **(Figure 3F)**. HifiCNV and CNVPytor missed this.

Finally, by utilizing the breakpoint information from Sniffles, Spectre was able to report base-pair-exact breakpoints in 7 of the 23 previously reported CNVs **(Supplementary Table 3)**.

Together, these results demonstrate that Spectre complements existing CNV and SV callers by identifying copy-number alterations associated with complex and terminal genomic rearrangements.

### Population mode identifies CNV inheritance and enables cohort-scale analysis

To show the scalability of Spectre and highlight the population mode further, we have run Spectre on 1,019 R9 ONT datasets from the 1000 Genome (1000G) project ^36^. In addition to the coverage data, we also generated SNVs for all 1,019 samples using Clair3 ^34^. Median coverage across the ONT samples was 16.06x, with an interquartile range (IQR) of 8.835x and a range of 1x to 139.21x (**Supplementary Figure 8**). Overall, Spectre required a median CPU time of 42.85 seconds per sample (**Supplementary Figure 9A**), or 120.39 seconds per sample when using SNVs as an additional filter (**Supplementary Figure 9B)**, and used close to 3GB of memory (**Supplementary Figure 10)**. Spectre identified an average of 24 CNVs per sample, a number that increased substantially in samples with lower coverage, suggesting an increased susceptibility to coverage-related artifacts **(Supplementary Figure 11)**. Thus, we removed samples with a median whole-genome coverage below 15x (**Supplementary Figure 8**), leaving 561 samples. Across the 561 samples, Spectre called 6,410 CNVs, divided into 3,619 DEL and 2,791 DUP, for an average of 11.43 CNVs larger than 25 kbp per sample (**Figure 4A**). The median CNV length of Spectre for the DEL was 39 kbp, with an IQR of 49 kbp and a range of 25 kbp up to 90.484 Mbp (**Figure 4B**). The median CNV length for a DUP is 56 kbp, with an IQR of 271 kbp and a range of 25 kbp up to 149.998 Mbp (**Figure 4B**). On closer inspection, we identified large variant events such as multiple CN3 DUPs on chr12 ranging from 3 Mbp to 45 Mbp with CN3 in NA19193 as described by Wang et. al. ^37^. Interestingly, in three samples (HG02143, HG03686, and HG03714) Spectre did not find any CNVs. Furthermore, the minor BAF (mBAF) supports the large DUP event across chromosome 12 (**Supplementary Figure 12)**. In the male sample HG02372, we found that expected chromosome X raw read coverage was doubled (**Figure 4C**), which we suspect fits the XXY/Klinefelter profile ^38^. In HG03511, which was annotated as female, Spectre identified chromosome-scale coverage reductions on chromosome X. Together with the observed b-allele frequency distribution, these findings suggest a discrepancy between the reported sample sex and the sequencing-derived sex chromosome complement. (**Figure 4C**) ^39^. Supporting this, along with the ploidy-normalized coverage at one, is the observed mBAF, which peaks at 0.0 (i.e., homozygous) and thus supports a male sample (**Supplementary Figure 13)** ^39^.

**Figure 4:**
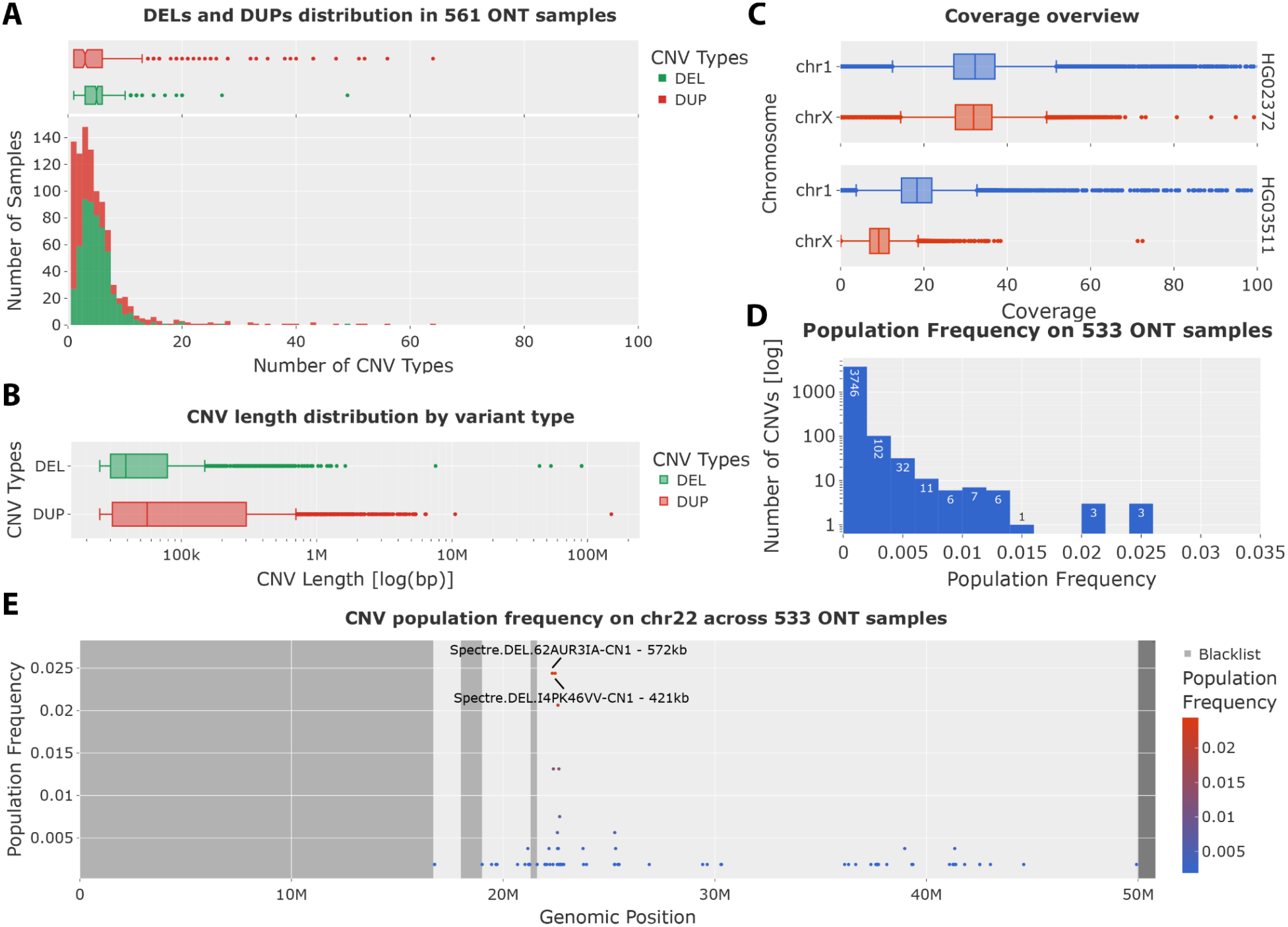
Spectre across 1019 ONT samples. **A)** Distribution of total numbers of DEL/DUP across 561 ONT 1kGV samples (three samples did not contain any CNVs). **B)** Length Distribution across 561 ONT 1kGV samples. **C)** Coverage comparison between the ploidy-normalized coverage of chromosome 1 and chromosome X on the male-labeled sample HG02372 and the female-labeled sample HG03511. **D)** Shows the CNV population frequency distribution across 533 ONT samples. **E)** Shows CNVs with the highest population frequency across all shared 533 samples located on chromosome 22.

Last, we compared the CNVs called with Spectre across the Illumina large variant dataset. First, we applied the Spectre population mode to the 561 samples to search for supporting CNVs within the Spectre cohort, which took 21.29 seconds, peaked at 1.44 GB of memory usage, and had a maximum resident set size of 2.26 GB. Next, because the Illumina dataset contained more than 2500 samples, we matched the Illumina and the Spectre population datasets (561 samples) down to 533 shared samples between the two datasets based on a minimum WGC of 15x or greater. In these 533 samples, Spectre called 3,917 CNVs (DEL 2,121 and DUP 1,796), of which 3,746 were singletons, and 171 were shared by more than one sample **(Figure 4D)**. Sorted by population frequency, we found two DELs of 421 kbp and 572 kbp shared by 13 samples (Population frequency: 2.44%) **(Figure 4E)**. In contrast, the Illumina dataset included 3372 CNVs (DEL 3272 and DUP 100). Across all variants from the 533 shared samples of Spectre and Illumina, 2027 Spectre CNVs generally overlap with Illumina CNVs **(Supplementary Table 4)**. We stratified the 2027 overlapping CNVs by variant type **(Supplementary Table 4)**. Among these, 2121 Spectre DELS overlapped with 1660 Illumina DELs, and 1796 Spectre DUPs overlapped with 54 Illumina DUPs.**(Supplementary Table 4)**.

## Discussion

Here we present Spectre, a fast and scalable CNV caller designed specifically for long-read whole-genome sequencing. Spectre combines normalized coverage with SNV-derived b-allele frequency information and, when available, breakpoint evidence from SV callers to identify large deletions and duplications across ONT and PacBio data. Across the Coriell benchmarks, Spectre recovered all seven CNVs supported by the sequencing data while maintaining a low false-positive rate. Analysis of the complex *MECP2* cohort showed its ability to recover large, terminal, and composite CNVs that other CNV and SV callers frequently missed or represented differently. In the absence of established ONT-specific CNV callers suitable for comparison, we evaluated HiFiCNV and CNVpytor, despite their original development for PacBio HiFi and short-read sequencing data, respectively. Applying Spectre to the 1,019 ONT genomes from the 1000 Genomes Project further showed that this approach can scale to population-level long-read datasets in minutes per sample. Together, these results highlight the complementary role of coverage-based CNV calling alongside breakpoint-based SV discovery for characterizing large genomic alterations.

Long-read sequencing is generally expected to simplify variant detection because individual reads can span repetitive and otherwise difficult regions^24,25^. Somewhat counterintuitively, this advantage does not directly translate to CNV detection. Read-depth-based CNV calling depends on the number of independent molecules sampling a genomic interval. At comparable genome-wide sequence coverage, LRS’s much longer reads yield far fewer independent reads than short-read sequencing across the same interval, making coverage shifts noisier and reducing the statistical support for distinguishing copy-number changes. This is particularly relevant for large CNVs, where short-read approaches can draw on thousands of independent fragments across an interval. Spectre addresses this limitation by combining coverage normalization and filtering with complementary evidence from SNV b-allele frequencies and SV breakpoints. The increased number of CNV candidates observed in lower-coverage R9 datasets highlights the importance of sufficient sequencing depth for reliable long-read-based CNV detection.

An important advantage of scaling CNV analysis across multiple genomes is that individual calls can be interpreted in the context of other samples rather than independently. Spectre’s population mode harmonizes CNVs across samples by copy-number state, variant type, and reciprocal overlap and reports the resulting calls in a multi-sample population VCF. In families, this enables direct comparison of parental and proband calls and allows Spectre to distinguish inherited from de novo CNVs in the evaluated trios. At population scale, the same framework identifies shared and private events, provides cohort population frequency information, and creates standardized CNV callsets for downstream association and population-genetic analyses. As long-read sequencing expands from individual genomes to thousands of samples, this transition from single-sample CNV discovery to jointly interpretable population callsets will become increasingly important.

## Conclusion

Spectre complements existing structural variant callers by enabling rapid coverage-based detection of large CNVs from long-read sequencing data. Its integration of allele-frequency and breakpoint evidence, chromosome-wide visualizations, and population mode facilitates the interpretation of complex rearrangements, inheritance analysis and population-scale CNV discovery.

## Methods

### Spectre

Spectre is a copy number variation (CNV) caller for long-read sequencing offering three modes: CNVCaller, removeNs, and Population.

#### CNV Calling

##### Coverage

The primary module of Spectre is the CNVCaller, which evaluates copy number variants using read depth (coverage) profiles. To reduce computational overhead and smooth base-level sequencing noise, Spectre uses aggregated read depth over genomic windows (bins) of 1kbp instead of individual base-pair-level read depth. These regional coverage profiles can be efficiently extracted from sequencing alignments using tools such as Mosdepth^29^. To ensure the integrity of the coverage signal and prevent artifacts, we recommend using only reads with a mapping quality (MAPQ) of 20 or higher.

##### Dealing with unresolved regions in the Reference Sequence

In addition to the coverage file, Spectre requires a FASTA reference sequence, which can be provided either uncompressed (.fa) or compressed (.fa.gz) with the --reference parameter. Spectre utilizes the reference genome to extract contig lengths and to mark unresolved genomic regions (later referred to as ‘N regions’). Spectre saves all ‘N’ regions of a given reference sequence in a tab-separated metadata file (.mdr), to later ignore any CNV overlapping with unresolved regions. Spectre provides MDR files for the human reference GRCh37 and GRCh38 (grch37.mdr and grch38.mdr).

##### Blacklists

The user can provide a list of genomic regions (in BED format) to avoid reporting CNVs, using the ‘--blacklist’ parameter. This can exclude known problematic regions, such as telomeric and centromeric regions, where coverage may be suboptimal due to mapping or other issues. Spectre comes with four blacklist BED files, which can be downloaded from the Spectre data directory on GitHub. They are based on UCSC gap data from GRCh37 and GRCh38 and exclude the entire Y chromosome. The UCSC gap data is stored in the files “grch37_blacklist.bed” and “grch38_blacklist.bed” which exclude 8.69% (GRCh37) and 7.25% (GRCh38) of the reference genome, respectively. Furthermore, we included extended blacklist regions: “grch37_blacklist_spectre.bed” and “grch38_blacklist_spectre.bed” which extend telomeric and centromeric regions, excluding 12.31% (GRCh37) and 12% (GRCh38) of the reference genome, respectively. We strongly recommend using the modified blacklist, as it accounts for the most difficult regions that have not been masked or where we have found mapping issues across multiple independent GIAB samples.

##### Coverage Normalization

Spectre converts the raw coverage into “ploidy coverage”, meaning that for a given region with no copy number changes, the coverage should be close to its ploidy (i.e two for humans).

To establish the baseline coverage of the copy number neutral (CNN) state, Spectre uses two different procedures depending on the provided data: If only coverage is provided, the CNN will be computed as the median coverage across the whole genome. Moreover, if SNVs are provided (parameter: --snv), Spectre computes a second CNN value using heterozygous variants within a restricted VAF range of (0.5 -/+ 0.12) that have a minimum quality of 10 and pass the PASS filter. Here again, the CNN is computed as the median coverage over all selected sites. In this case, if the SNV-derived coverage median falls outside the acceptable range ((*median*(*coverage* _*READS*_) ± *SD*(*coverage* _*READS*_ )), Spectre will emit a warning.

After determining the CNN, Spectre uses a multi-stage approach to normalize coverage. First, a rolling median with a window length of 500 bins is applied to establish a local baseline for the read coverage. This accounts for natural, large-scale fluctuations in the read coverage across different genomic regions.

Next, we center the read-depth coverage signal around 0 to derive a detrended baseline signal. From this, we calculate the local noise floor using the median absolute deviation (MAD) and add a small offset of 10^−6^ (ϵ ) to avoid divide-by-zero errors *local MAD* = *Median*_300_ (| *x* − *Median*_300_ (*x*) |) + ϵ. To reduce the effect of small jitters in the coverage data due to noise, we apply a sharpening noise gate which 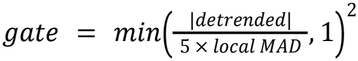 . To adjust for samples that indicate genome-wide coverage lower than 30X, we introduce a penalization value alpha that limits the minimum coverage at 10X (**Term 1.1**). To get a scaled coverage signal (**Term 1.2**), whenever the coverage is not 0, we apply the rolling median (bin 500) from before the detrended signal, along with the gate, the dampening function, and a robust z-score compression.

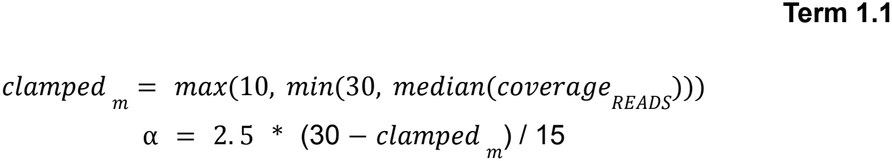

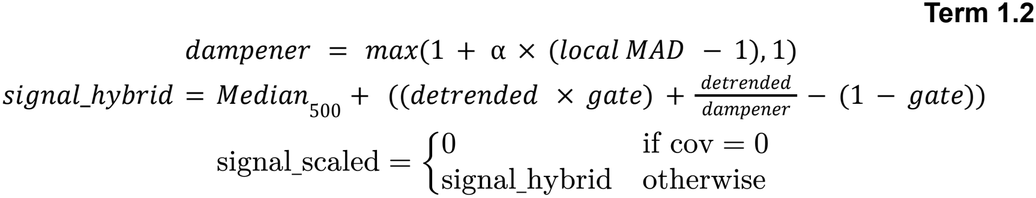

In the last step, the scaled signal is normalized using the coverage median, and multiplied by the individual chromosome ploidy state. The default ploidy level for Spectre is two and can be changed with the flag ‘--ploidy’ followed by an integer. If specific alterations on a per-chromosome basis are required (e.g. different sex between samples), the flag ‘--ploidy-chr’ followed by a “key:value” pair and separated by a comma (e.g. --ploidy-chr chrX:1,chrY:1) can be used.

##### DEL and DUP detection

Spectre uses two different coverage thresholds to select for candidate regions and reported CNVs. The first ones (called initial) are derived from the 10th and 90th percentiles of genome-wide coverage data for the DEL and DUP, respectively. The second thresholds (called strict) are derived from the 2.5th and 97.5th percentiles for the DEL and DUP, respectively. These thresholds are also ploidy-normalized for each chromosome. Finally, we clip each threshold to the chromosome ploidy state: -1+0.075 for DEL and ploidy +1-0.075 for DUP.

##### CNV calling

The process of detecting CNVs can generally be divided into three stages: candidate selection, candidate refinement, and filtering.

##### Candidate selection

Spectre iterates over the coverage data and a local coverage-change variable using a rolling median with a bin size of six. At each point in the chromosome Spectre checks if the coverage is part of any restricted region (undefined or blacklisted). Next, to generate a CNV candidate, Spectre compares whether the normalized coverage signal crosses the initial DEL and DUP thresholds. If the primary constraints are met, Spectre applies a secondary check requiring the local coverage change at that position to be less than 0.3. This threshold mitigates the effect of noise peaks and generation of artificial CNVs. Provided both constraints are met, Spectre adds the coverage and position values to the current CNV candidate; otherwise, the current CNV is terminated, and a new CNV candidate is generated with the current coverage and position values. For each CNV, the copy number is derived from the median normalized coverage within the CNV region and compared against the expected chromosome-specific ploidy state (e.g., 2 for autosomes and 1 for hemizygous sex chromosomes). To classify a CNV as a DEL or DUP, the CNV copy number must be below or above the expected ploidy number. To add a terminated CNV candidate for further downstream analysis, it must contain at least ten coverage bin sizes long (e.g., 10kbp with a bin size of 1kbp). After adding all CNV candidates to the raw CNV candidate list, Spectre generates a unique 8-character ID for each candidate.

##### CNV candidate merging

After the candidate selection, Spectre iterates over CNV candidates and merges contiguous candidates whenever five constraints are met:

1. The CNV candidates need to be of the same type (DEL or DUP)
2. The same copy number (CN) status (e.g., copy number 0, 1, 3, 4, etc.) also needs to be the same.
3. The median normalized coverage of the current CNV candidate meets the strict DEL or DUP thresholds.
4. Neighboring CNVs are merged based on their relative size to the “gap” between them, using a dynamic threshold. Spectre uses the sizes of the two CNV candidates to determine the maximum distance allowed for merging. The mean of the two CNV candidate sizes (**Term 2.1**) is calculated and used in a non-linear function (**Term 2.2**), converted to a percentage value, and multiplied by the mean size (**Term 2.3**). The maximum distance at which two CNVs can potentially merge is clipped at a minimum of 10kbp and a maximum of the CNV median plus one bin size (**Term 2.4**):

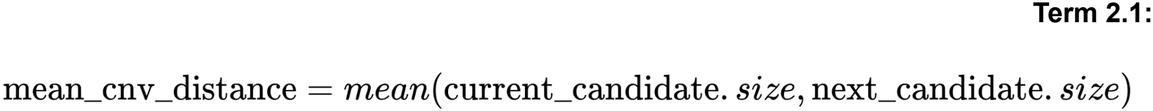

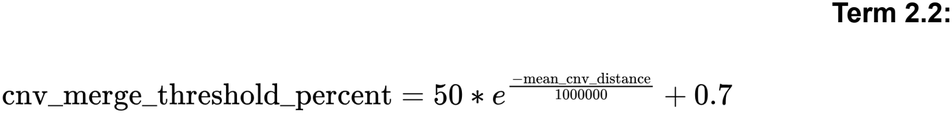

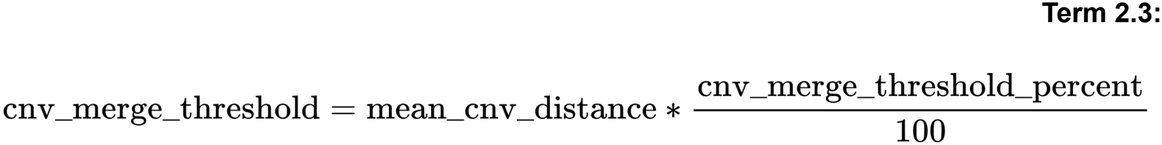

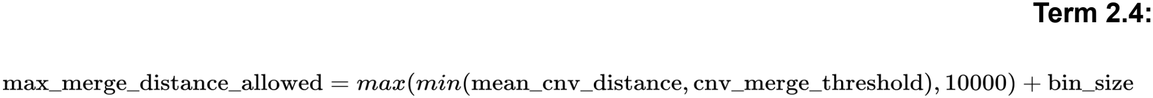
5. Spectre checks if the “gap” between two candidate CNVs is within a blacklisted region. In the initial merging phase, CNV candidates are not allowed to merge across blacklisted regions to avoid over-merging. However, after no more CNV candidates can be merged, a final run allows merging over blacklisted regions if they are within 25kbp of the start or end of a blacklisted region.

After merging Spectre applies a process called scaffolding. The main goal of scaffolding is to fill the gaps over which the two CNV candidates have been merged. The coverage between the gap start and end in the merged CNV is replaced with the median of the combined original coverage data from the two CNV candidates. This ensures the integrity of the new CNV without introducing unwanted coverage outliers from outside the original CNVs.

##### CNV Filtering

Next, Spectre applies quality checks over all candidate CNVs after merging.

1. The CNVs are compared against the minimum CNV length (default 25 kbp). If the CNV is smaller than the minimum CNV length, it is discarded.
2. Each CNV copy number is compared to the chromosome ploidy-dependent CNN state. A CNV is filtered out if, for example, its CN state is 2 and the chromosome’s ploidy-dependent CN state is also 2.
3. Spectre compares the coverage of the CNV candidate to the surrounding coverage to determine whether the CNV candidate was derived from noise. To do this Spectre assesses the candidate’s coverage similarity against the flanking upstream and downstream regions. To determine where to sample the surrounding coverage, Spectre calculates a dynamic offset distance *offset* = *max*(10 × *bin size*, 0. 5 × *minimum CNV length*). The upstream regions span [*CNVstart* − *offset* − 5 *kbp, CNVstart* − 5 *kbp*] and downstream regions span [*CNVend* + 5 *kbp, CNVend* + *offset* + 5 *kbp*]. A flanking region is considered valid if it contains enough non-blacklisted coverage values. The number must be greater than 0. 5 × (*offset*/*bin size*). For each CNV candidate and each flanking region, the coverage mean and standard deviation (SD, capped at 0.5) are calculated, and the SD is scaled by 0.5. The CNV candidate mean is then compared against the valid flanking region. A CNV candidate is flagged as ‘too similar’ to a region if its mean falls between the boundaries of the region (**Term 2.5**). The CNV candidate passes the filter only if it is distinctly different from both surrounding regions.

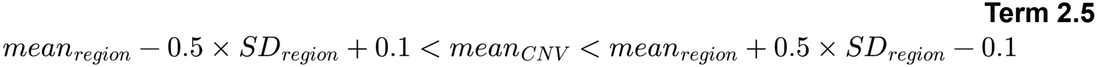
4. Spectre evaluates the internal coverage trend of the CNV candidate relative to the adjacent genomic region in four steps. First, coverage is sampled relative to the CNV candidate size at the start (10%), middle (50%), and the end (90%). Spectre defines upstream and downstream regions to assess surrounding coverage using the CNV candidate size (*s*), a distance percentage (*d* = 10%), and a window size (*w* = 10%). The upstream region spans from *CNVstart* − *s*(*d* ± *w*/2) to, and the downstream region from to *CNVend* + *s*(*d* ± *w*/2). Thus, we effectively sample a region from 5-15% of the CNV size away from each boundary. To avoid extreme offsets, we cap positions at a maximum of 1 Mbp from the CNV candidate. A flanking region is considered valid if it does not overlap with any previously called CNV candidates or blacklisted regions. If valid, the region’s mean coverage is computed, and the internal CNV points are evaluated against the upstream and downstream region means. For DELs, the candidate must pass two checkpoints (DUPs follow the opposite logic). First, the coverage at the 10% and 90% marks of the CNV candidate must be lower than both the upstream and downstream region means (**Supplementary Figure 14A**). Second, the internal coverage must follow the slope between the upstream and downstream regions. If the region slope is positive, the 10%, 50%, and 90% points must be in ascending order(**Supplementary Figure 14B**); if the slope is negative, they must be in descending order. To account for noise, a slack variable of 0.1 is included. If a CNV candidate fails either the boundary or trend check, or the flanking regions are invalid, it fails the filter.
5. Spectre evaluates the proportion of internal coverage values that agree with the expected DEL and DUP thresholds to limit the amount of CNVs derived from noise. After empirical testing, and because smaller CNVs are more susceptible to noise, we found that applying three size-dependent minimum coverage agreement ratio thresholds instead of a single linear function preserves the intent of this filter without adding unnecessary complexity (**Term 3.1**). The ratio sizes are calculated for small (<50 kbp), medium (50-100 kbp), and large (>100 kbp) CNVs (**Term 3.1**). The minimum required agreement ratio scales dynamically with CNV length, starting at 85% for small CNVs and converging at 36.5% for larger CNVs. If the ratio of the CNV candidate internal coverage does not meet the DEL/DUP thresholds at the minimum required filter ratio, the CNV candidate fails the filter.

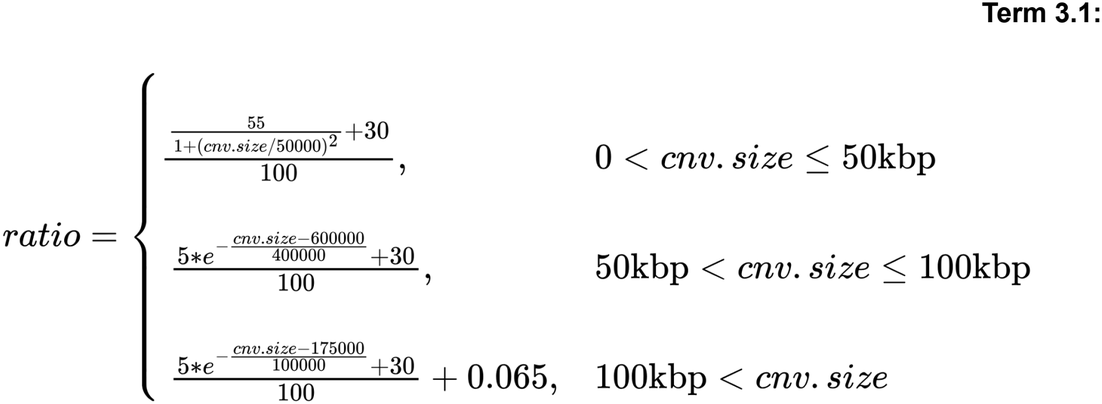
6. Spectre filters out larger CNVs (>=100kbp) with noise characteristics that deviate from the whole genome baseline. Spectre establishes this baseline by calculating coverage deltas across 100 non-overlapping 1Mbp regions. If a CNV candidate’s median coverage delta falls outside the 49th and 51st percentile of the baseline coverage delta distribution, the CNV coverage is considered too noisy and discarded.
7. An optional filter can be applied to the final CNV using the b-allele frequency (BAF), provided a VCF file with SNVs is supplied. To determine the BAF within the CNV candidate region, the tool retrieves all SNVs from the provided SNV file within the CNV start and end positions. To avoid the influence of noise, we add an offset facing inwards from the CNV flanking sites. After empirical testing, we used a standard offset of 10 kbp for CNVs larger than 50 kbp and a smaller, CNV-size-dependent offset (**Term 4.1**). The main idea behind the offset for smaller CNVs is to preserve as many SNVs as possible within the CNV while avoiding potentially noisy regions around the CNV start and end positions.

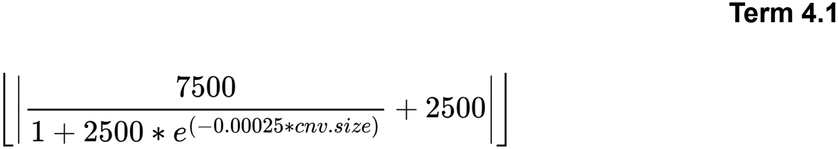

The SNVs are then filtered for substitutions only, with FILTER set to PASS, and a minimum quality of 10. If fewer than 10 SNVs are present, a LOW_SNV tag will be added in the FILTER column of the VCF. To determine the BAF, SNVs must have the AD tag, which contains the reference count (RC) and the alternative count (AC) for the base pair. If the AD tag is present, calculate the BAF by dividing AC by the sum of RC and AC. To be independent of which allele is the alternative and reference, we calculate the minor BAF (mBAF). If the value is greater than 0.5, subtract it from 1. After retrieving all mBAFs, Spectre calculates the median and compares it to the perfect heterozygous BAF (0.5) minus the slack variable (0.12). If the median mBAF is smaller than 0.5-0.12, Spectre compares it against the expected allele frequency (eAF) based on the CNV copy number, with a slack variable of ±0.2. For example, the eAF for CN1 would be 0 or 1, resulting in eAF regions [0;0.2] and [0.8;1], assuming ploidy 2. If a specific chromosome like chrX has a ploidy state of 1, the eAF is limited to [0;0.2] and [0.8;1] automatically. For every CNV candidate that did not pass the optional filters, e.g., the BAF filter, a BAF_FAIL tag is added to the VCF at the end. If a CNV candidate passes all six mandatory filters, it moves to the next stage.

Because the remaining CNV candidates have already passed initial filtering, Spectre performs a final merge round. Merging can occur:

1. If both CNVs have the same CNV type
2. If both CNVs have the same CNV status.
3. If the median coverage of both neighboring CNV candidates is within 0.2.
4. The merged distance between CNVs as defined in **Term 5.1**.

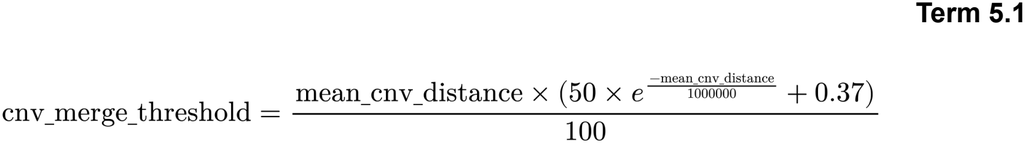

If all four filters are passed, the CNVs are merged one final time until no further merging is possible.

##### Scoring

After applying all transformation and filtering processes, Spectre scores CNVs using a Phred-like score derived from a Z-score. The goal is to indicate how likely an error is when calling the variant. Thus, we used the Z-score because it is easy to understand and compares CNV coverage to the coverage distribution from 10% randomly selected coverage values from the whole-genome sample. The resulting score is capped at plus or minus 10 to avoid any extremes. Because the p-value is hard for many people to interpret, we converted it into a Phred-like quality score (**Term 6.1)**, which ranges from 0 to 255 and expresses the likelihood of an error. Because the l phread-like quality score of 60 would translate to an error rate of 1:1,000,000, we cap the final metric to a range of 0 to 60 as anything above 60 would not yield a significant difference in scoring.

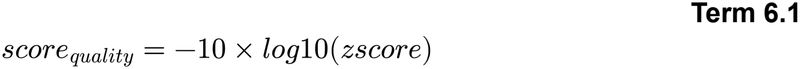

Additionally, Spectre can search for supporting breakpoints in the SNF from Sniffles for later downstream analysis. For this, the Sniffles SNF file must be converted to an SNFJ file using the tool SNF2JSON. SNF2JSON converts the SNF file, which holds Python objects, into a JSON structure while retaining all information. The SNFJ file can be provided to Spectre with the flag ‘--snfj’ followed by the path of the file. To search for supporting breakpoints for DEL and DUP CNVs, Spectre uses by default BND, INS, and INV. Depending on whether the CNV is a DEL or DUP, DEL SV or DUP SV breakpoints are used in addition. A supporting breakpoint start/end position must be within 5 times the coverage bin size of the start/end position of the final CNV candidate. If support is found, a flag in the INFO section of the resulting VCF files will be set to true (SVSUPPORT=TRUE). Additionally, the SV variant type, id, and distance (negative before the CNV position) are added to the INFO field for the CNV start (SVSUPPORT_START) and end (SVSUPPORT_END) positions.

##### Output files

Spectre reports all final CNV candidates in four file formats. First, the CNV calls are reported in BED format, which is tab-separated and includes, in addition to the mandatory columns, the variant type, length in base pairs, and average CNV coverage. Second, the CNV calls are reported in a VCF (version 4.2) file. Third, Spectre outputs a coverage/CNV plot for each chromosome in PNG format.

Fourth, Spectre generates a compressed file (SPC extension) that can be utilized with Spectre’s optional population mode, which looks for CNVs across different samples. Unlike the BED and VCF files, Spectre stores the parameters used, the initial and final CNV candidates, and the optional AF data for each CNV candidate as text in a compressed JSON-like structure.

#### Searching for variants in a larger population

In Spectre’s population mode, Spectre searches for supporting CNVs across all provided samples per chromosome. A match requires an identical CNV type (DEL/DUP), CN, and an overlap meeting the reciprocal overlap threshold (default 80%). To calculate the reciprocal overlap, first determine the general overlap of two CNVs *overlap* = *min*(*CNV*1_*End*_, *CNV*2_*End*_) − *max*(*CNV*1_*Start*_, *CNV*2_*Start*_). Next, the overlap is divided by each CNV length *overlap* / *CNV*1_*Length*_ and *overlap* / *CNV*2_*Length*_, and if both values are equal to or greater than the reciprocal overlap thresholds, the two CNVs fulfill the reciprocal overlap constraint.

CNVs that have been selected to match other CNVs are marked and will not be added to further analysis to prevent duplicate entries.

After searching for matching CNVs, Spectre outputs a population VCF that contains in the sample fields the genotype (GT), homozygosity proportion (HO), genotype quality, average coverage read depth (CD), and the sample ID (ID). Unsupported samples receive, by default, a NULL ID. Additionally, a binary support factor (SUPPVEC) string (e.g., 1101) is added to the INFO field, where each character represents a sample column. A ‘1’ indicates at least one supporting CNV in the sample. For each matching CNV, Spectre recalculates the Phred-like score and CD using the median and the most frequent GT.

~~~
*# Example code*
spectre Population \
--candidates sample_1.spc sample_2.spc sample_n.spc \ *#* .*spc sample files*
--sample-id batch1 \ *# suffix for the population vcf: population_mode_batch1*.*vcf*.*gz*
--output-dir /my/output/dir \ *# output directory*
--reciprocal-overlap 0.8 \ *# Optional: 80% reciprocal overlap*
--snfj-only *# Optional: only search CNVs with breakpoint support*
~~~

### CNV calling performance on whole genome sequencing datasets with different whole genome read coverage

To evaluate the performance of Spectre on varying LR read depths, we sub-sampled the three commercial DNA samples from the Coriell Institute (NA11428, NA13590, NA21886; initial coverage 30x-35x) to 30x, 25x, 20x, 15x, 10x, and 5x using samtools (1.23.1). The subsampling fractions were computed as the ratio of target depth to baseline whole-genome coverage across chr1-22, X, Y, and MT (estimated with mosdepth), rounded to four decimal places, and capped at 0.9999 to prevent rounding rollover. Reads were subsampled via samtools view -b -s using a fixed random seed of 42 for reproducibility, and all output BAM files were indexed with samtools index.

~~~
*# Calculate SEED*.*FRAC (cap at 0*.*9999 so rounding never rolls over to* .*10000)*
SUBSAMPLE_ARG=$(awk -v t=“$TARGET” -v s=“$SOURCE_COV” -v seed=“$SEED” ‘BEGIN {
    frac = t / s
    if (frac >= 0.99995) frac = 0.9999
    printf “%d.%04d”, seed, int(frac * 10000 + 0.5)
}’)
samtools view -@ “$THREADS” -b -s “$SUBSAMPLE_ARG” “$INPUT_BAM” -o “$OUT_BAM”
samtools index -@ “$THREADS” “$OUT_BAM”
~~~

### Datasets availability

To evaluate the performance of Spectre three commercial DNA samples (NA11428, NA13590, NA21886) from the Coriell Institute and sequenced them using the R10 Oxford Nanopore kit at the Human Genome Sequencing Center at Baylor College of Medicine. Next, we used samples from Carvalho et. al. ^8,19^, which correspond to 27 available long-read whole-genome sequencing datasets from individuals with reported CNV on chromosome X in the *MECP2* genomic area. *MECP2* is a dosage-sensitive gene, and duplications or triplications in this region can result in neurodevelopmental disorders that can lead to seizures, Autism, or lung infections, or to death^8,19^. The dataset involves complex CNV arrangements at the end of the chromosome, which are challenging for other tools to call. To evaluate CNV calling at scale and compare long-read-derived CNVs with short-read-derived CNVs, we used 1,019 publicly available samples from the Vienna dataset of the 1000 Genomes Project, sequenced using the R9 Oxford Nanopore kit ^36^. The 1,019 samples can be downloaded directly from the 1000 Genomes website or via the S3 bucket (s3://1kg-ont-vienna/hg38/ ).

We compared the Vienna dataset against the publicly available CNVs called by Illumina from a population VCF containing over 2,500 samples. https://ftp.1000genomes.ebi.ac.uk/vol1/ftp/phase3/integrated_sv_map/supporting/GRCh38_positions/ALL.wgs.integrated_sv_map_v2_GRCh38.20130502.svs.genotypes.vcf.gz

For the Coriell, *MECP2*, and 1000G Vienna datasets, we called SNVs using Clair3 (v2.0.1), which we also added to the Spectre analysis.

### Benchmarking

To call CNVs, all reads were aligned using minimap2 (2.31-r1302) and samtools (1.23.1) to either the GRCh37 reference for the Coriell and Mendelian case datasets or GRCh38 for the 1,019 ONT samples from the 1000G Vienna dataset.

~~~
samtools cat -b ${TMP_DIR}/${LIST_MODBAM} | samtools fastq - | \
minimap2 -ax map-ont -t ${THREADS_MINIMAP} -y ${REFERENCE} - | \
samtools sort -m 2G -@ ${THREADS_SAM_SRT} - > ${TMP_DIR}/${OUTPUT_FILE_PREFIX}.bam
samtools index -@ ${THREADS_MINIMAP} ${TMP_DIR}/${OUTPUT_FILE_PREFIX}.bam
~~~

#### Spectre

To run Spectre we provide the mosdepth coverage file and the Clair3-derived SNV VCF from the same BAM file, a sample ID, output directory, and the reference sequence. To speed up analysis, we added a pre-calculated metadata file (.MDR) for the reference sequence. To restrict Spectre to confident regions, we used blacklist file (Coriell: grch37_blacklist_spectre.bed, Mendelian diseases: grch37_blacklist_spectre.bed without the masking of chrX of the first 5 Mbp of chrX and all of chrY, and grch38_blacklist_spectre.bed), and applied a minimum CNV length of 25 kbp. Depending on the sample sex, we provided the expected ploidy state for each chromosome.

#### Spectre (Female sample)

~~~
spectre CNVCaller --coverage <coverage.regions.bed.gz> --snv <snv.vcf.gz> --sample-id
<sample_id> --output-dir <output_dir> --reference <REFERENCE.fa.gz> --metadata
<n-regions.mdr> --blacklist <blacklist.bed> --min-cnv-len 25000 --ploidy-chr X:2
~~~

#### Spectre (Male sample)

~~~
spectre CNVCaller --coverage <coverage.regions.bed.gz> --snv <snv.vcf.gz> --sample-id
<sample_id> --output-dir <output_dir> --reference <REFERENCE.fa.gz> --metadata
<n-regions.mdr> --blacklist <blacklist.bed> --min-cnv-len 25000 --ploidy-chr X:1,Y:1
~~~

#### HiFiCNV

When calling CNVs with HiFiCNV (1.0.1-4de7d40), we used the default settings published on the HiFiCNV GitHub. We used the same BAM files used to derive the coverage and SNV data Spectre uses, as well as the same reference file. We downloaded and used similar exclusion and expected copy number files based on the reference sequence and the samples’ sex. Because the chromosome names did not match, we adjusted them to follow the same nomenclature. Finally, we specified the number of threads and the output directory for the CNV results.

#### HiFiCNV (Female sample)

~~~
hificnv --bam <INPUT_BAM> --ref <REFERENCE.fa> --exclude <cnv.excluded_regions.REF.bed.gz>
--expected-cn <expected_cn.hg19.XX.bed> --threads <THREADS> --output-prefix <OUTPUT_DIR>
~~~

#### HiFiCNV (Male sample)

~~~
hificnv --bam <INPUT_BAM> --ref <REFERENCE.fa> --exclude <cnv.excluded_regions.hg19.bed.gz>
--expected-cn <expected_cn.hg19.XY.bed> --threads <THREADS> --output-prefix <OUTPUT_DIR>
~~~

#### CNVPytor

Similar to HiFiCNV, we used the default settings for CNVPytor (1.3.2) as posted on the official CNVPytor GitHub page. We changed the CNV size range to a minimum of 25kbp and saved it as script.sytor file, which we used across all samples.

~~~
*# script*.*sytor*
set Q0_range 0 0.5
set p_range 0 0.0001
set p_N 0 0.5
set size_range 25000 inf
set print_filename out.vcf
print calls
quit
cnvpytor -root file.pytor -view 10000 < script.sytor
~~~

#### Sniffles

To derive structural variants (SVs), we used Sniffles2 (2.8.1) with default parameters, using the same BAM files in combination with all tools. The variants are then output as VCF and SNF files for variant evaluation.

~~~
sniffles -i <INPUT_BAM> -v <OUTPUT_VCF> --snf <OUTPUT_SNF> --threads <THREADS>
~~~

To use the breakpoint information from Sniffles in Spectre with the ‘--snfj’ flag, we converted the Sniffles SNF file to a SNFJ file using SNF2JSON (v0.1.0).

~~~
snf2json <OUTPUT_SNF> <{OUTPUT_SNF>j.gz
~~~

For calling SNVs, we used Clair3 with default parameters using the same BAM files as for all other analyses. For the 1019 samples, we used the reference sequence based on hg38 as described by the 1000G project. Because the ONT long-read data was sequenced with the R9 ONT kit, we used the r941_prom_sup_g5014 Clair3 model. The resulting SNVs are then used for Spectre.

#### Clair3

~~~
run_clair3.sh -ref_fn=./1KG_ONT_VIENNA_hg38.fa.gz
--model_path=./clair3/models/r941_prom_sup_g5014 --threads=<THREADS> --platform=ont
--bam_fn=<INPUT_BAM> --output=<OUTPUT_DIR>
~~~

#### Evaluation

Runtime was measured running the Spectre on the three Coriell and 1019 1000G samples on an Apple M2 Max (64 GB RAM) system. All execution times and memory usages were extracted using the time function.

~~~
*# Spectre with COV*
/usr/bin/time -l spectre CNVCaller --coverage $COVERAGE_PATH --sample-id $SAMPLE_NAME
--output-dir “${OUTPUT_DIR}” --reference $REFERENCE --metadata $MDR --blacklist $BLACKLIST
--min-cnv-len $MIN_CNV_LENGTH --ploidy-chr $PLOIDY_CHR --no-snv-file >
${OUTPUT_DIR}/spectre.log 2>&1
*# Spectre with COV and SNV*
/usr/bin/time -l spectre CNVCaller --coverage $COVERAGE_PATH --sample-id $SAMPLE_NAME
--output-dir “${OUTPUT_DIR}” --reference $REFERENCE --metadata $MDR --blacklist $BLACKLIST
--min-cnv-len $MIN_CNV_LENGTH --ploidy-chr $PLOIDY_CHR --snv $SNV_FILE >
${OUTPUT_DIR}/spectre.log 2>&1
~~~

To determine the true positives (TP), false positives (FP), and false negatives (FN) between the different tools, we used bcftools (1.23.1) and bedtools (v2.31.1). CNVs were filtered for DEL/DUP only, showing a PASS or LOW_SNV flag in the FILTER tab, a minimum CNV length of 25 kbp, and 80% coverage of the tier 1 regions from the Genome in a Bottle (GIAB) benchmark. Because many of the tier 1 regions are fragmented, we could not just use bedtools ‘intersect’ to filter CNVs for a minimum tier 1 coverage of 80%. Thus, we used a simple Python script that compares the tier 1 regions with the CNV and keeps a CNV if 80% of the CNV within the tier 1 region. Additionally, using bedtools ‘intersect ‘, we filtered out all CNVs that covered 80% or more of the blacklisted regions.

To determine the TP rate, we intersected the filtered benchmark with the filtered tool VCF using a reciprocal overlap of 80%. Here, we kept the original entry from the benchmark CNV if any tool CNV overlaps with it.

~~~
bedtools intersect -a “${benchmark_file}” -b “${result_tool_file}” -wa -u -r -f “${overlap}”
-header> “${result_inBoth}”
~~~

To determine the FP rate, we intersected the filtered tool VCF with the filtered benchmark VCF with a reciprocal overlap of 80%.

~~~
bedtools intersect -a “${result_tool_file}” -b “${benchmark_file}” -v -r -f “${overlap}”
-header> “${result_inTool_notinTruthset}”
~~~

For the FN rate, we intersected the benchmark VCF with the filtered tool VCF with a reciprocal of 80%.

~~~
bedtools intersect -a “${benchmark_file}” -b “${result_tool_file}” -v -r -f “${overlap}”
-header> “${result_inTruthset_notinTool}”
~~~

To determine the available benchmark CNVs (P) and the TP, FP, and FN rates, we counted the lines in each resulting VCF while excluding lines starting with a ‘#’.

~~~
P=$(grep -cv ‘#’ “$benchmark_file”) # in benchmark benchmark
TP=$(grep -cv ‘#’ “$result_inBoth”) # in both benchmark and tool
FP=$(grep -cv ‘#’ “$result_inTool_notinTruthset”) *# in tool but not in benchmark*
FN=$(grep -cv ‘#’ “$result_inTruthset_notinTool”) *# in benchmark but not in tool*
~~~

#### CNV filtering of Spectre and Illumina dataset

To compare the number of Spectre CNVs to Illumina CNVs from the 1000 Genomes project, we used the publicly available variant Population VCF from the 1000 Genomes dataset. https://ftp.1000genomes.ebi.ac.uk/vol1/ftp/phase3/integrated_sv_map/supporting/GRCh38_positions/ALL.wgs.mergedSV.v8.20130502.svs.genotypes.GRCh38.vcf.gz

To compare only CNVs, we first had to update the chromosome names to include ‘chr’ in front of the chromosome name, filtered the population VCF for CNVs that can be denoted as a combination of different ALT Strings, CN, CNV, DEL, DUP, and a minimum CNV length of 10 kbp to determine if any shared CNVs occur. To get the overlapping CNVs from both datasets we used bedtools intersect with the -u flag to count the CNVs only once as described in bedtools. The used script can be viewed in the official Spectre GitHub in the scripts folder.

### Tools

Tools used for analysis in this manuscript: Spectre: 0.2.2-patch-july-08-2026, snf2json: v0.1.0, HiFiCNV: 1.0.1-4de7d40, CNVPytor: 1.3.2, Sniffles: 2.8.1, Clair3: v2.0.1, Samtools: 1.23.1, Bcftools: 1.23.1, Bedtools: v2.31.1, Mosdepth: 0.3.14, Minimap2: 2.31-r1302

## Abbreviations

1000G: 1000 Genome Project
BAF: B-allele frequency
bp: base pairs
BED: Browser Extensible Data
CD: Coverage read depth
chr: Chromosome
CNN: Copy number neutral state
CN: Copy number
CNV: Copy number variant
CVD: Cardiovascular diseases
DEL: Deletion variant
DUP: Duplication variant
FDR: False discovery rate
FN: False negative
FP: False Positive
GB: Gigabyte
GT: Genotype
HO: Homozygosity Proportion
INS: Insertion variant
IQR: interquartile range
kbp: kilobase pairs
LRS: Long-read sequencing
lrWGS: long-read whole-genome sequencing
LR: Long reads
MB: Megabyte
Mbp: megabase pairs
min_cnv_len: Minimum CNV length
mBAF: minor B-allele frequency
ONT: Oxford Nanopore
PacBio: Pacific Biosciences
PCR: Polymerase Chain Reaction
P: Possible variant
Coverage: read depth
SRS: Short-read sequencing
SR: Short-reads
SNV: Single nucleotide variant
SPC: Spectre file format
SUPPVEC: Support vector
SV: Structural variant
BND: Translocation variant
TRP: Triplication variant
TP: True Positive
VCF: Variant Call Format
WGC: whole-genome coverage

## Declarations

### Patient enrollment

The 27 individuals (proband and parents) included in this study were enrolled into research protocols approved by the institutional review board (IRB) at Baylor College of Medicine and the Pacific Northwest Research Institute (H-29697 and H-47127 and WIRB 20202158).

### Availability of data and materials

Spectre GitHub: https://github.com/fritzsedlazeck/Spectre The three Coriell datasets (NA11428, NA13590, and NA21886) are available at coriell.org (https://www.coriell.org/0/Sections/Search/Sample_Detail.aspx?Ref=NA11428&Product=DNA, https://www.coriell.org/0/Sections/Search/Sample_Detail.aspx?Ref=NA13590&Product=DNA, and https://www.coriell.org/0/Sections/Search/Sample_Detail.aspx?Ref=NA21886&Product=DNA) and were aligned to GRCh37.

27 ONT datasets that represent cases of Mendelian disorders have SRA BioProject ID PRJNA953021 and database of Genotypes and Phenotypes (dbGaP) ID phs002999.v1.p1 and were aligned to GRCh37.

The 1000 Genomes datasets (GRCh38) were downloaded from https://www.internationalgenome.org/data-portal/data-collection/1kg_ont_vienna

### Authors’ contributions

P.S. developed and implemented Spectre, performed the benchmarking and data analyses, and drafted the manuscript. L.F.P. contributed to software development, data analysis, and manuscript preparation. C.M.B.C. contributed the MECP2-associated rare disease datasets and provided expertise in the interpretation of complex genomic rearrangements. F.J.S. conceived and supervised the study, contributed to the methodological development and interpretation of the results, and wrote the manuscript together with P.S. All authors reviewed and approved the final manuscript.

## Acknowledgements

We want to thank Alexey Zabelkin and Sergey Nurk for helpful discussions and feedback on Spectre.

