## Supplementary figures for "Spectre: A rapid copy number caller for long reads"

### Supplement material

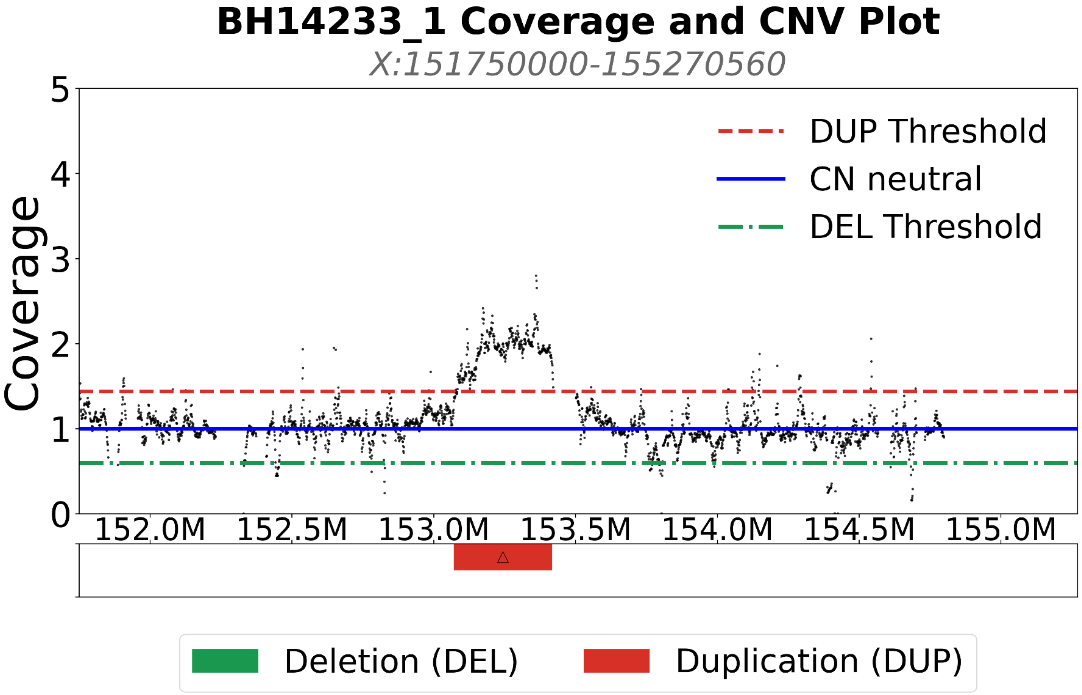



***Supplementary Figure 1: Coverage plot of the male proband BH14233 (MECP2).*** *The ploidy-normalized coverage plot of chromosome X in the sample BH14233 shows a DUP event at X:153,071,000–153,418,000 (347 kbp). Thus, it overlaps with the known coordinates of X:153,084,841-153,414,342. The CNV event was missed by both HiFiCNV and CNVPytor, but called by Sniffles at X:153,084,620-153,483,866*

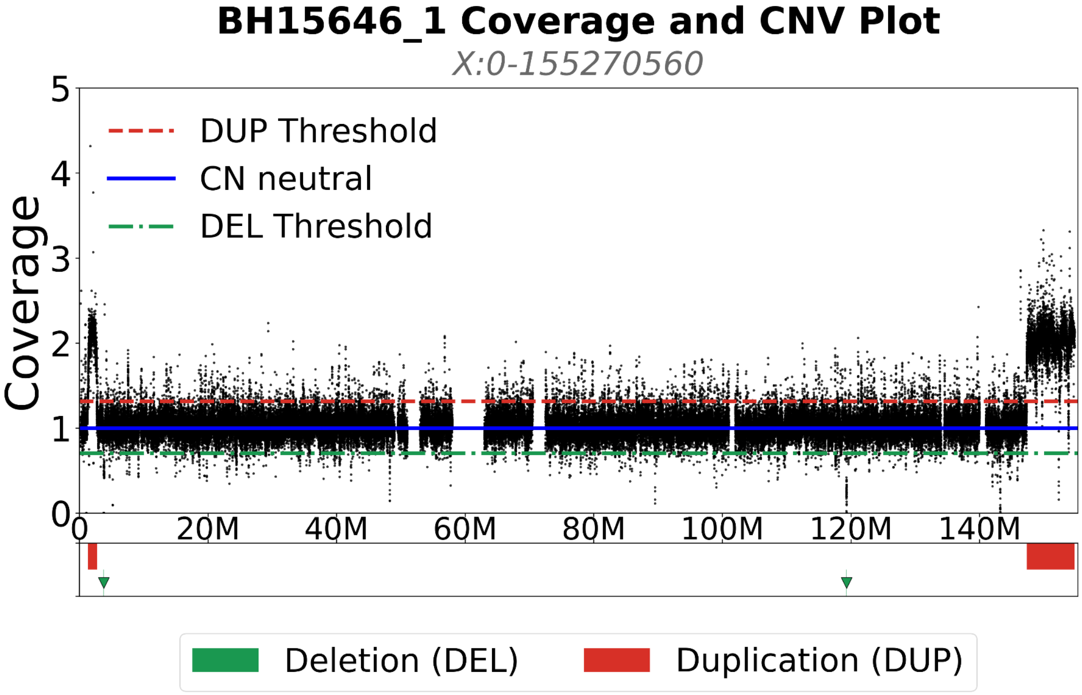



***Supplementary Figure 2: Coverage plot of the male proband BH15646 (MECP2).*** *The ploidy-normalized coverage plot of chromosome X in the sample BH15646_1 indicates two larger DUP events at X:1,323,000-2,749,000 (1.426 Mbp) and X:147,331,000-154,796,000 (7.465 Mbp). Based on the known coordinates, we expected a DEL at X:0-1,405,994, but it was missing, and the coverage data show no DEL event. Spanning X:1,406,919-147,326,058, Sniffles detected an inversion, which the coverage data identify as a copy-number-neutral region.*

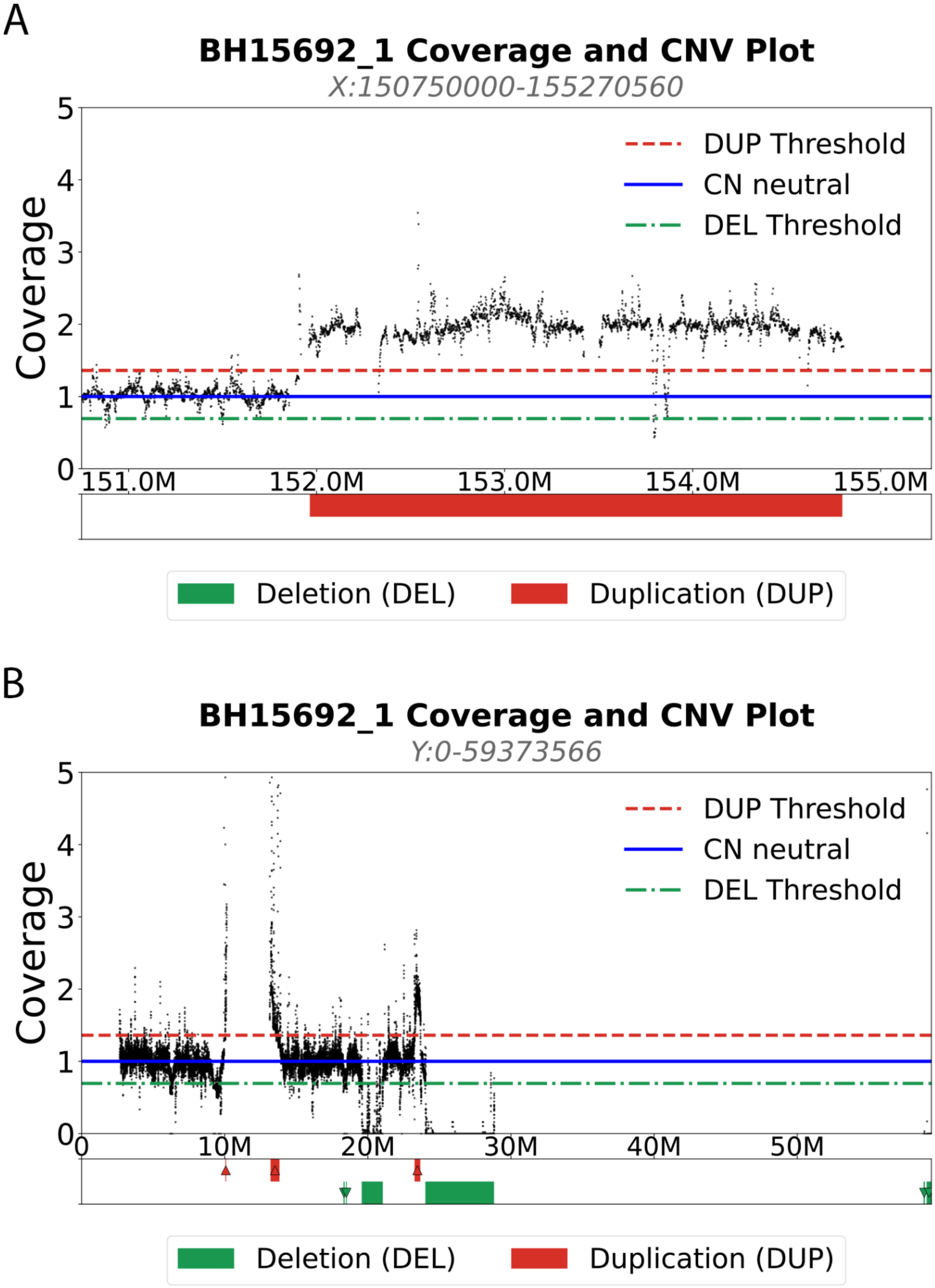

A
BH15692_1 Coverage and CNV Plot
X:150750000-155270560
Coverage
5
4
3
2
1
0
DUP Threshold
CN neutral
DEL Threshold
151.0M
152.0M
153.0M
154.0M
155.0M
Deletion (DEL)
Duplication (DUP)
B
BH15692_1 Coverage and CNV Plot
Y:0-59373566
Coverage
5
4
3
2
1
0
DUP Threshold
CN neutral
DEL Threshold
0
10M
20M
30M
40M
50M
Deletion (DEL)
Duplication (DUP)

**Supplementary Figure 3:** ***Coverage plot of the male proband BH15692 on chrX and chrY (MECP2). A)*** *Spectre called a 2.8 Mbp DUP event X:151,964,000-154,796,000 across the known location of chrX from 151,905,254 to 154,796,000, which was missed by HiFiCNV and CNVPytor. Sniffles called a BND event from chrX 151,904,176 until the end of the telomere.* ***B)*** *Shows the coverage plot across chrY where Spectre called the known DUP (Y:23243948-23655166) at Y:23263000-23664000 and a partial DEL event at Y:24018000-28815000, terminated by the N-Region in the reference sequence. HifiCNV called a DEL event at Y:23,860,001-28,818,000, but CNVPytor and Sniffles missed it.*

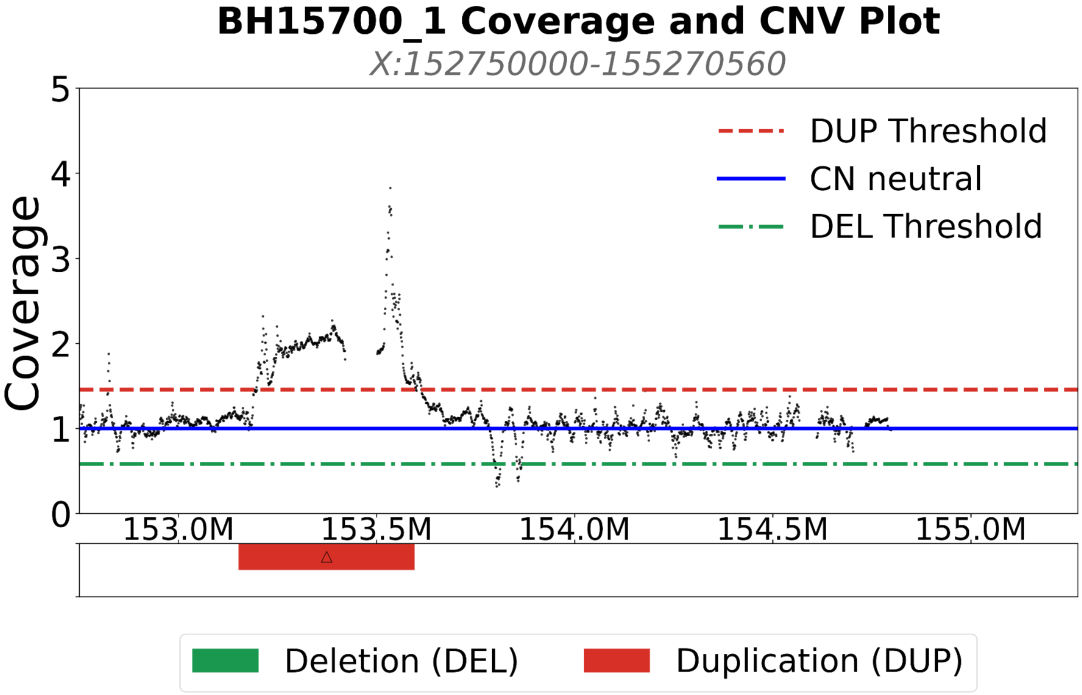



**Supplementary Figure 4 (MECP2)**: ***Coverage plot of the male proband BH15700 on chrX.*** *Spectre called a 458 kbp DUP at X:153,152,000-153,610,000 across the complex DUP/TRP/DUP CNV region (known coordinates: X:153,131,406-153,409,337 / X:153,523,170-153,565,901 / X:153,575,989-153,623,000). HifiCNV and CNVPytor missed this event, and Sniffles called an INV at X:153,131,086-153,520,844.*

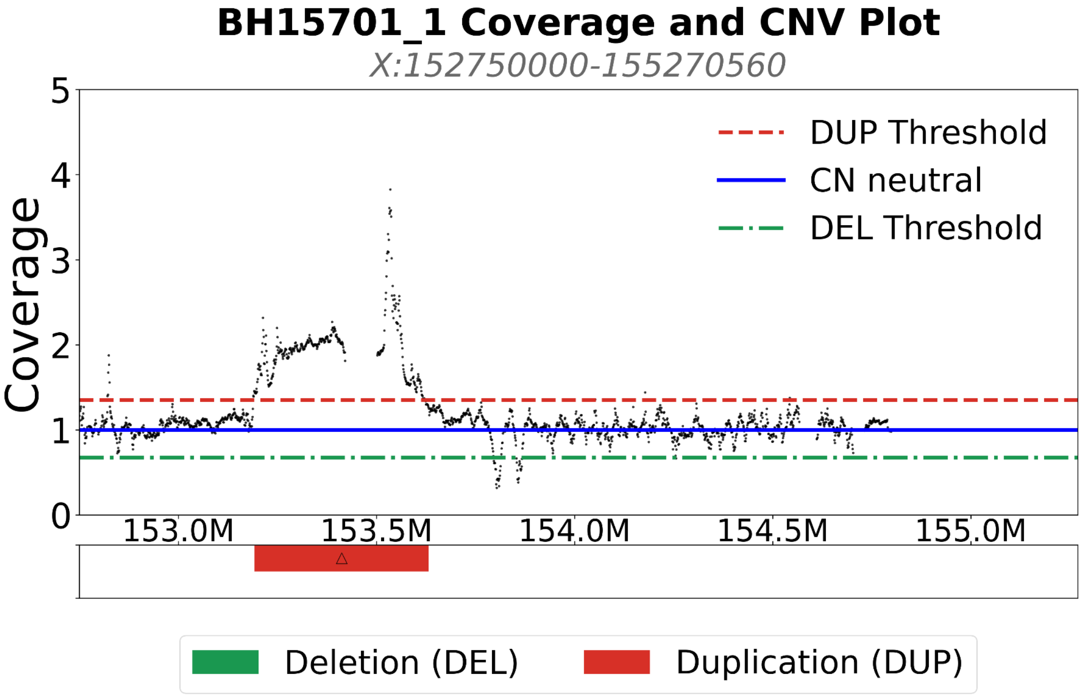



***Supplementary Figure 5 (MECP2)**: **Coverage plot of the male proband BH15701 on chrX.** Spectre called a 440kbp CN2 DUP at X:153,192,000-153,632,000 across a known DUP/TRP/DUP CNV region (X:153,189,181-153,420,198 / X:153,505,485-153,565,901 / X:153,575,989-153,623,000). HifiCNV and CNVPytor missed the event, while Sniffles called an inversion at X:153,188,685-153,499,734.*

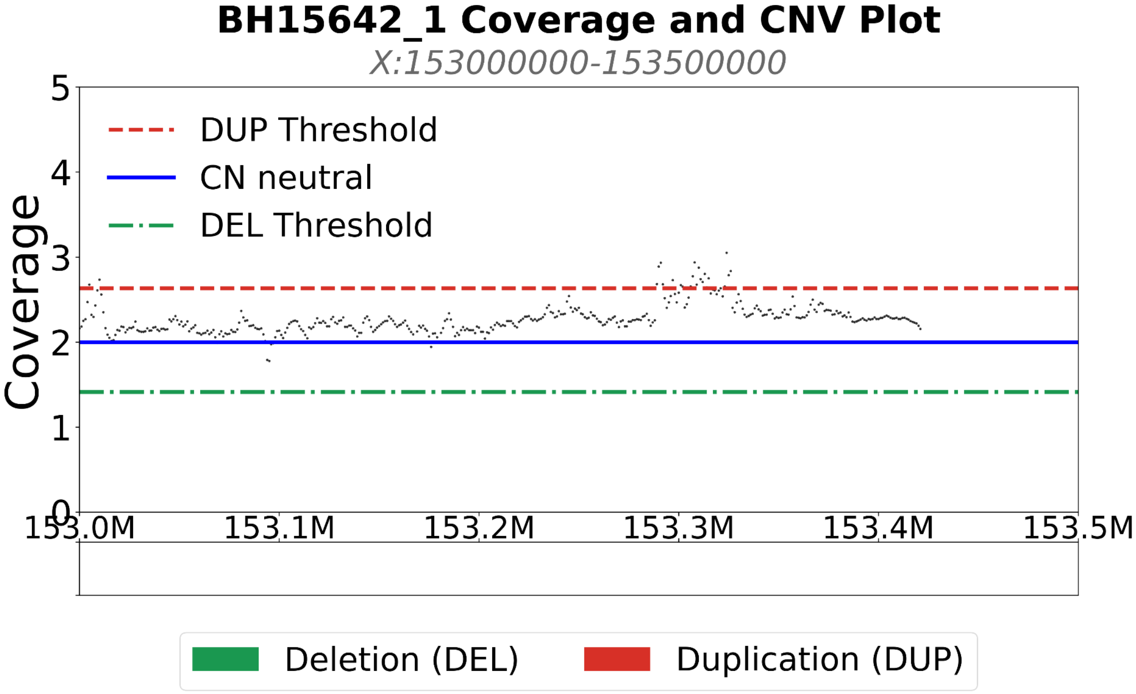


***Supplementary Figure 6: Coverage plot of the female proband BH15642 on chrX (MECP2)**. Spectre struggled to call the tandem duplication at X:153289589:153399165 (known position). In this region, the noise level appears high. Similar to HifiCNV and CNVPytor, it did not call any CNV event in this region. Sniffles called a DUP at X:153,289,208-153,386,550.*

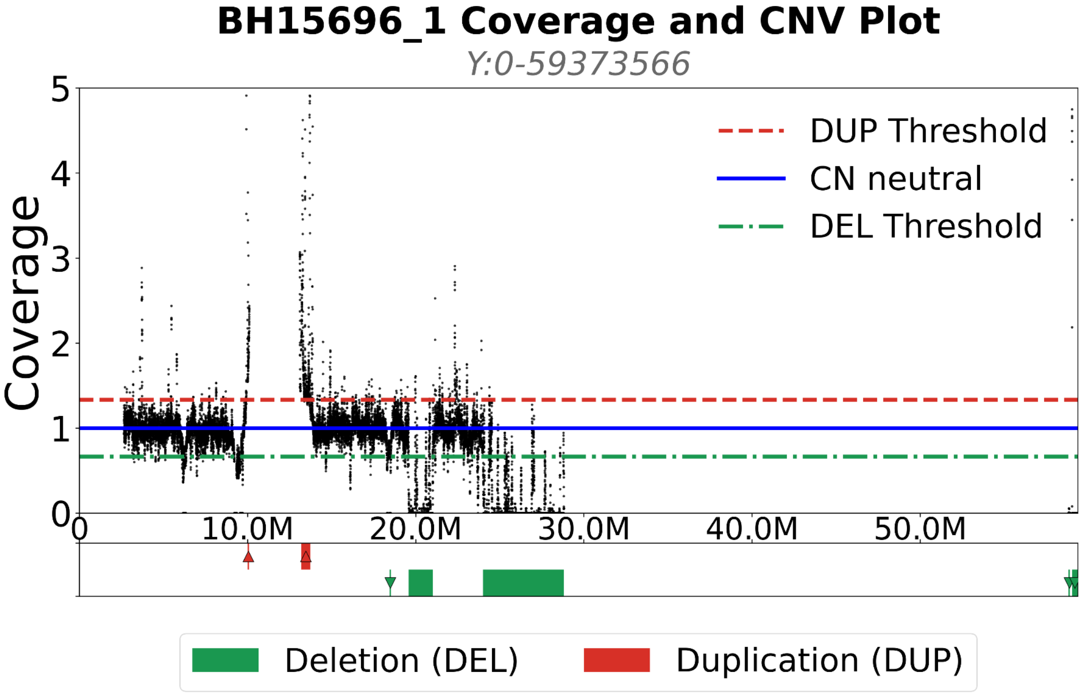


***Supplementary Figure 7: Coverage plot of the male proband BH15696 on chrY (MECP2)**. Partial DEL called by Spectre at Y:24,008,000-28,815,000, as the rest of the known DEL (Y:24,008,000-59,373,566) was masked by the blacklist. HifiCNV called a small DEL at Y:28,442,001-28,818,000. CNVPytor and Sniffles 2 missed the DEL.*

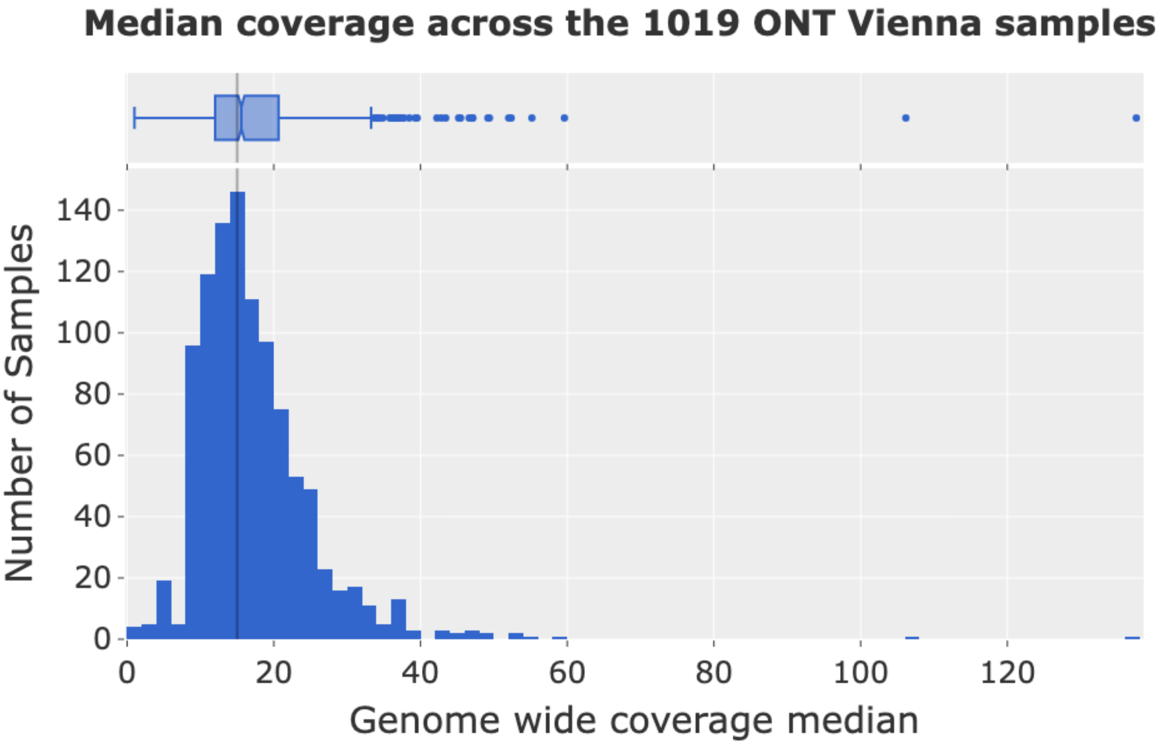


***Supplementary Figure 8 (1000G): Coverage distribution of 1019 samples.*** *Shows the distribution of the median coverage derived using Mosdepth across all 1,019 ONT samples. The vertical line at the genome-wide coverage median of 15 shows the cutoff above which samples are considered for further analysis.*

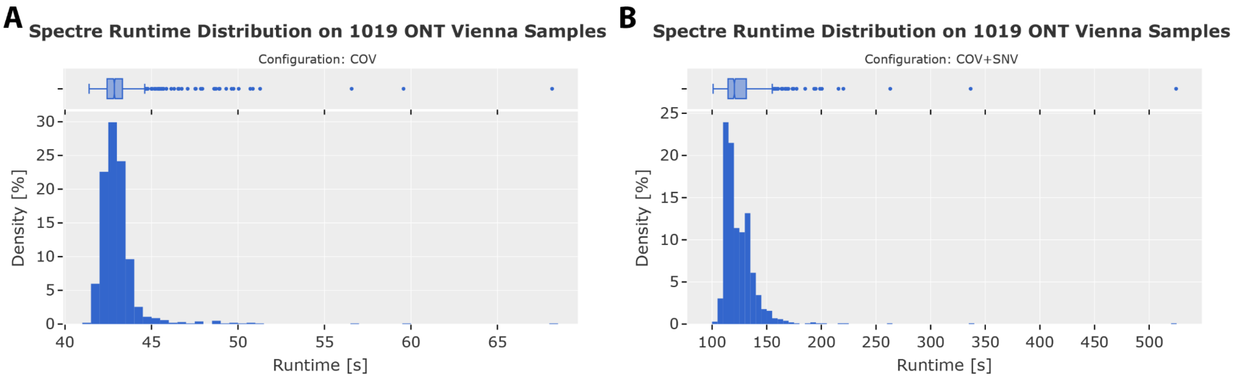


***Supplementary Figure 9 (1000G): Spectre execution time. A)*** *Distribution of Spectres execution time with a median of 42.85 seconds, an interquartile range (IQR) of 0.89 seconds, and a range of 41.39 seconds to 68.16 seconds.* ***B)*** *Distribution of Spectres execution time with SNVs as an additional filter, with a median of 120.39 seconds, an interquartile range (IQR) of 16.66 seconds, and a range of 100.91 seconds to 524.63 seconds.*

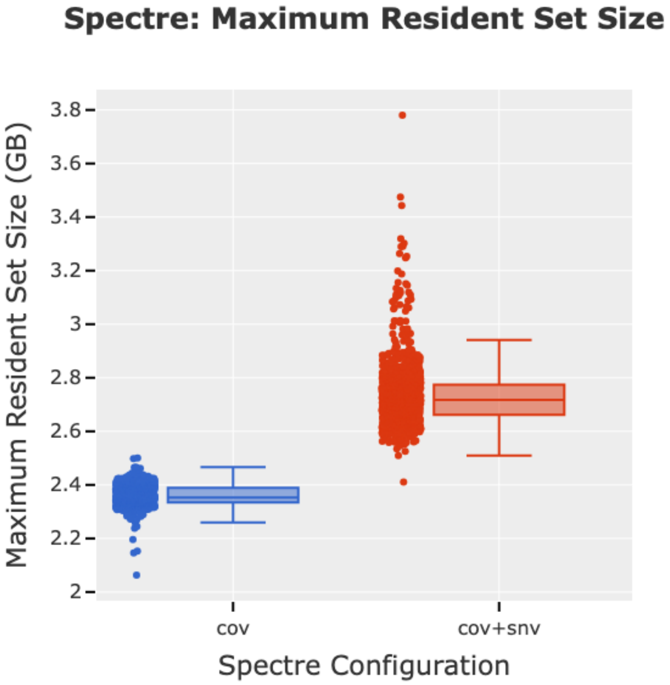


***Supplementary Figure 10 (1000G): Spectre memory usage.*** *Shows the maximum resident set size when running Spectre CNVCaller with only coverage (left: blue), with a median of 2.35 GB, an IQR of 0.05 GB, and a range of 2.06 GB to 2.5 GB. When running Spectre with SNVs (right: red), the maximum resident set size had a median of 2.72 GB, an IQR of 0.11GB, and a range of 2.41GB to 3.78 GB.*

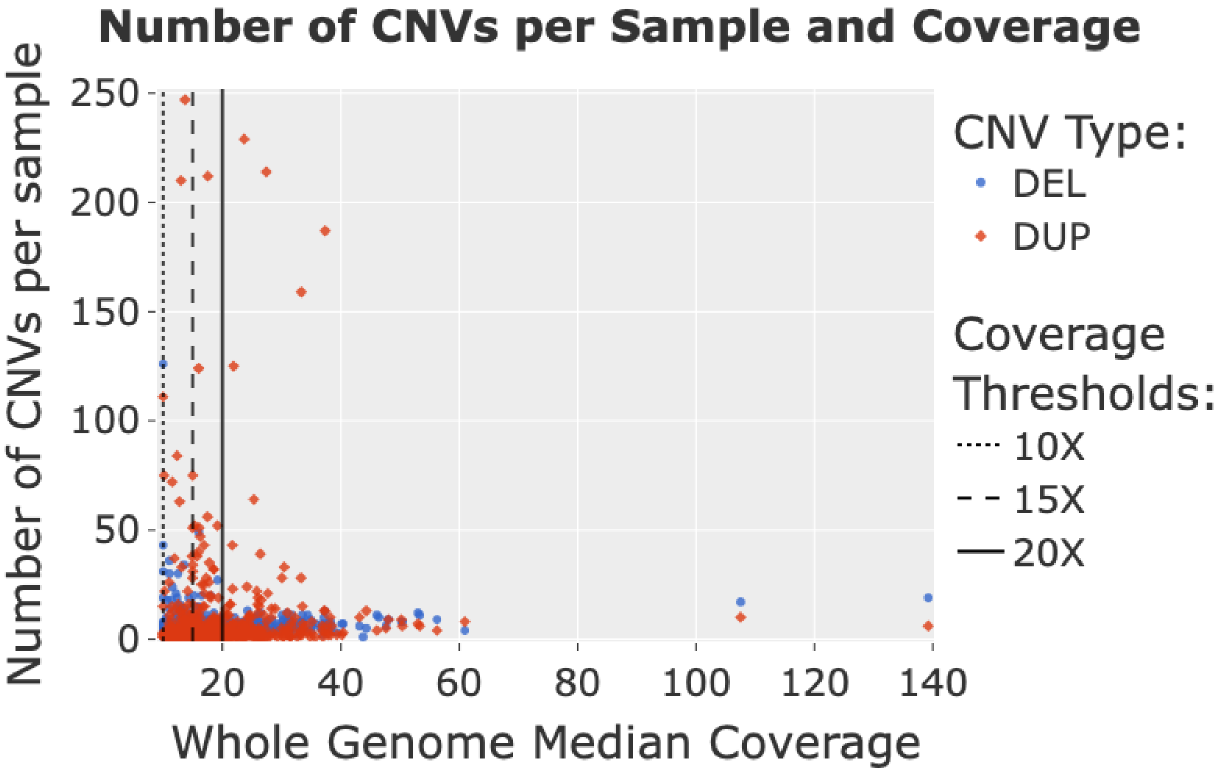


***Supplementary Figure 11 (1000G): CNVs per sample at a coverage level of 10X or greater.*** *Comparing the number of copy number variants (CNVs) per sample (y-axis) to the whole-genome median coverage per sample. Deletions (DEL) are highlighted in blue as dots, while duplications (DUP) are highlighted in red as diamonds. The coverage thresholds are indicated by the dotted (10X), dashed (15X), and solid (20X) vertical lines.*

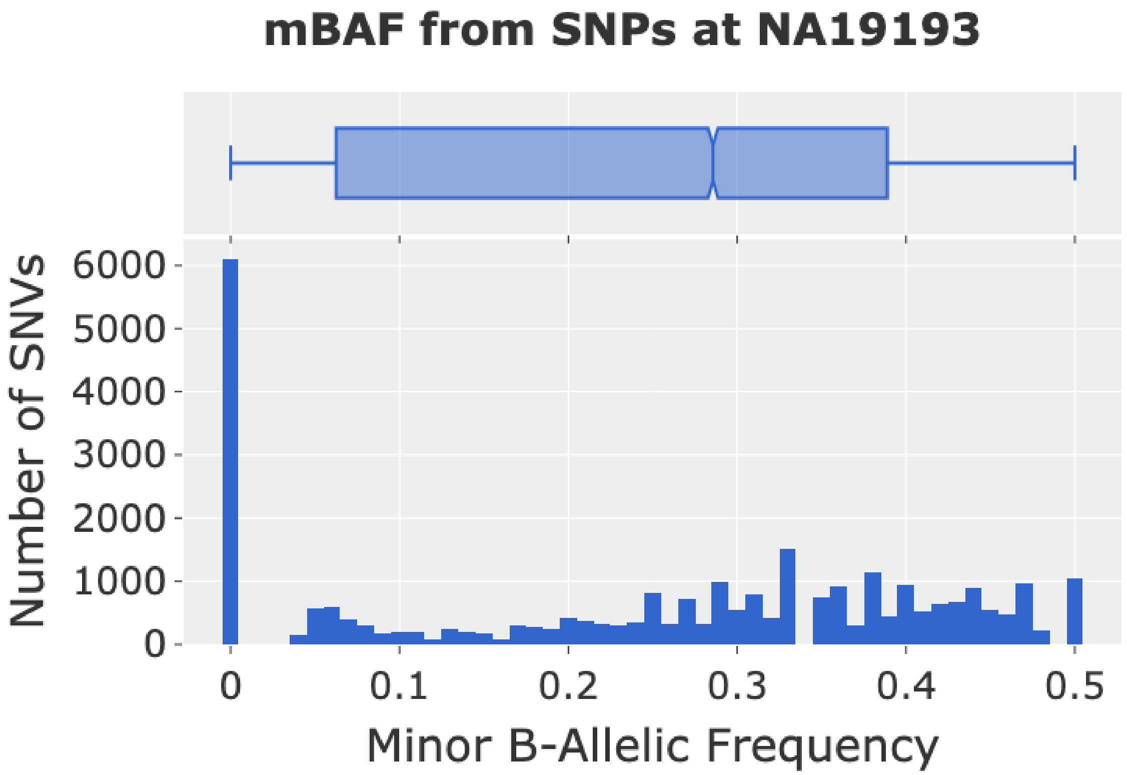


***Supplementary Figure 12 (1000G): Minor B-Allele Frequency on chromosome 12:*** *Shows the minor B-Allele Frequency (mBAF) across the seven neighboring duplication events with a copy number of 3 (CN3) spanning chromosome 12 in NA19193. The median mBAF was calculated as 0.285, with an IQR of 0.326 and a span from 0.0 to 0.5. Comparing the median mBAF to the expected mBAF of 1/3 (0.333) for a CN3 event supports the whole-chromosome 12 DUP event.*

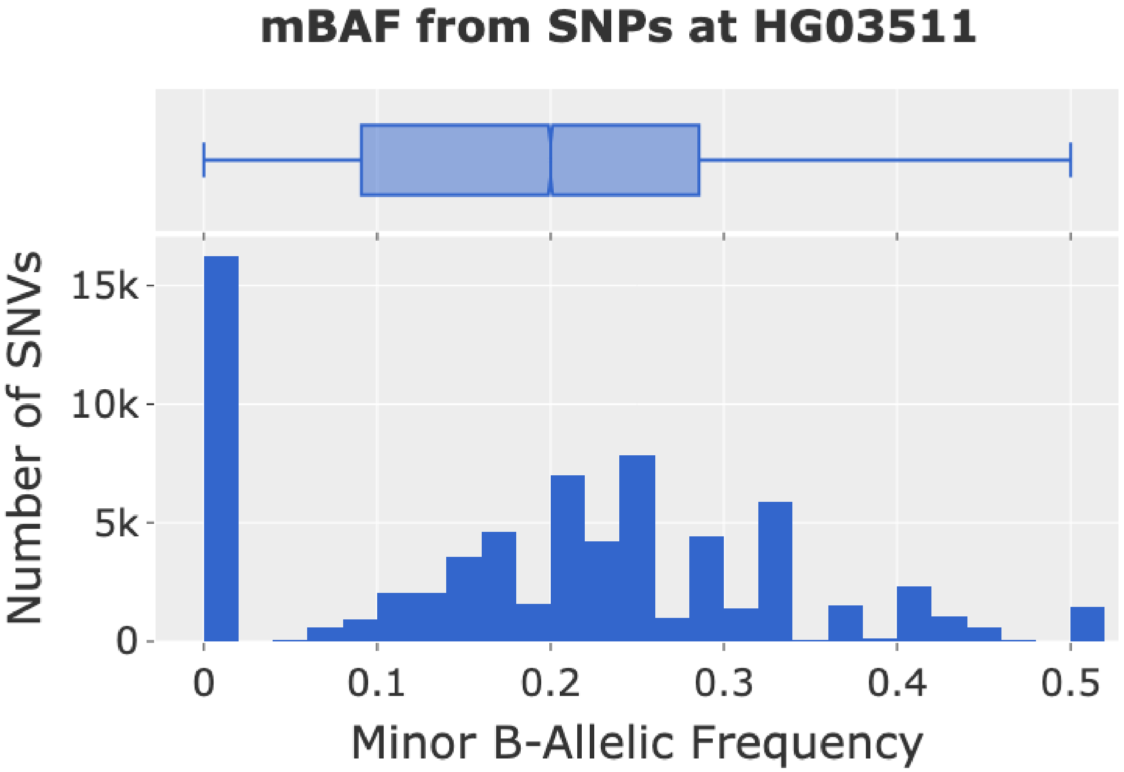


***Supplementary Figure 13 (1000G): Minor B-Allele Frequency on chromosomeX:*** *Shows the minor B-Allele Frequency (mBAF) across the two large heterozygous deletions with a copy number of one spanning over chrX in HG03511. The median mBAF was calculated as 0.2, with an IQR of 0.1948 and a span from 0.0 to 0.5.*

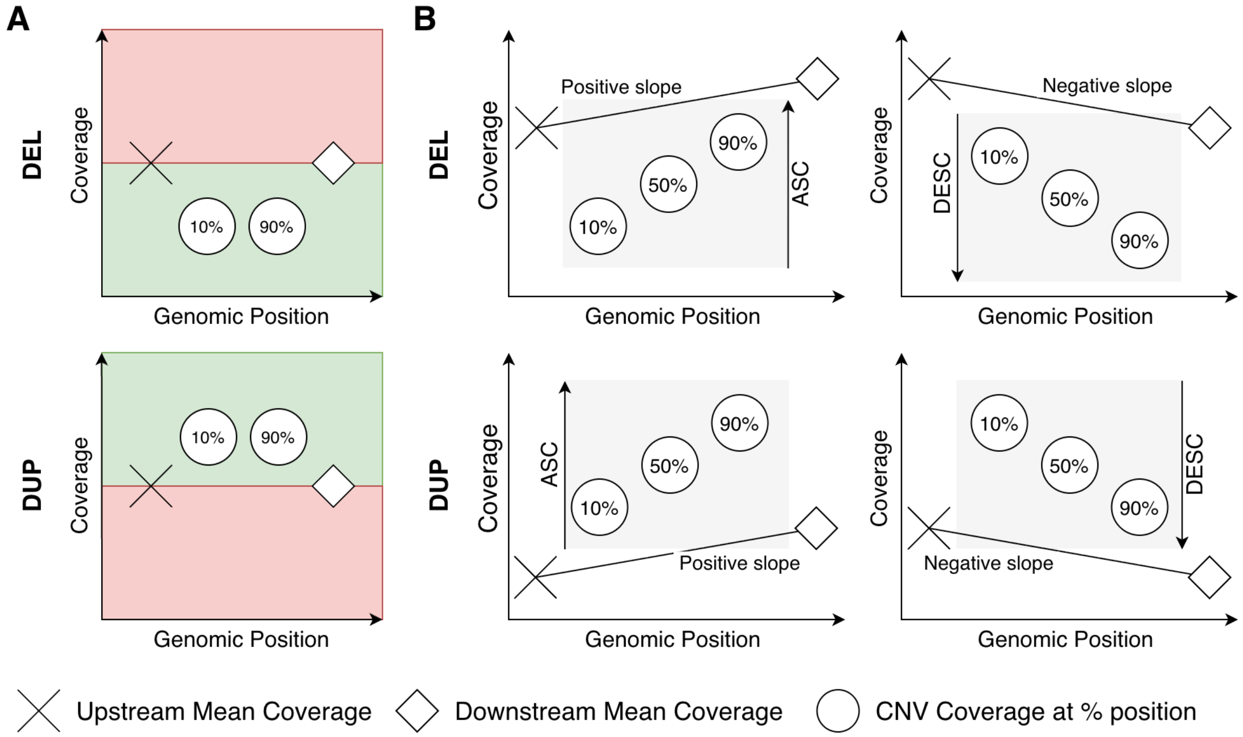


***Supplementary Figure 14**: **CNV slope filter. A)** First constraint: illustrates where the coverage at the 10% and 90% CNV positions has to be in relation to the mean coverage from the upstream and downstream regions in the case of a DEL and DUP. **B)** Shows the required order of the coverage values at the 10%, 50%, and 90% CNV positions and their relation to the upstream and downstream mean coverage.*
